# Automated *k*-mer-Based Curation and Expansion of Viral Reference Databases for Clinical Metagenomic Classification

**DOI:** 10.64898/2026.12.08.770922

**Authors:** Seungmo Lee, William O’Brien, Vivek Agarwal, Junqiong Joanne Qiu, Varada Abhyankar, Taryn Jakub, Traci Toy, Chongyuan Luo, Valerie Arboleda, Eleazar Eskin

## Abstract

Clinical metagenomic sequencing can detect viral pathogens without a target-specific assay, but the *k*-mer classifiers that make it practical at scale rely on reference databases to match reads against. Diagnostic sensitivity therefore depends on how well that database represents the strains circulating in patients. Expanding the reference with large public archives, such as the NCBI Viral NT dataset, improves sensitivity, but it also introduces contaminated and misannotated sequences whose shared *k*-mers raise false-positive classifications and push reads up the taxonomic tree. We present *Kascade*, an automated framework for *k*-mer-based curation and expansion of viral reference databases. Kascade evaluates each candidate sequence against a curated baseline index and passes it through a cascade of filters and *k*-mer masks that preserve specificity on target pathogens and remove identifiable sources of contamination. On contrived and clinical respiratory samples, the Kascade database substantially increases sensitivity for viruses poorly represented in RefSeq, maintains resolution on well-represented targeted specimens, and keeps false positives in the same low range as alignment-based clinical pipelines. Because curation happens once at database construction, these gains require no change to the classification algorithm and no alignment at runtime. Following continuous integration practice in software engineering, every new version of the database is created without manual curation and must pass regression validation and release testing on read sets of known pathogen status before it is released. Kascade can be rerun routinely as new genomes are deposited, allowing the database to keep pace with circulating strains while preserving classification specificity.

## 1 Introduction

The COVID-19 pandemic emphasized that accurate clinical diagnostics for viral pathogens are important for both patient care and public health management of infectious diseases. Widely used clinical viral diagnostics rely on targeted polymerase chain reaction (PCR) approaches and can identify anywhere from 1 to 25 viral targets [1]. Sequencing approaches include amplicon sequencing, which can fully sequence up to six viruses, or developed hybrid-capture enrichment, which can identify approximately 200 viruses and subtypes [2]. Both PCR and targeted sequencing provide accurate diagnostics but require tailoring to specified, target genomes. Metagenomics provides a new, target-agnostic avenue for diagnostics, in which whole genome or transcriptomic sequencing is applied to identify pathogens. Metagenomics allows for the identification of rare and emerging viruses without modification to the assay, and can serve as a day 1 diagnostic for future pandemics [3, 4].

In metagenomic diagnostics, sequenced reads are matched to a database containing pathogenic genomes to identify any pathogens present in the sample. Much progress has been made developing efficient and accurate approaches for metagenomic read mapping. In particular, “k-mer^1^” methods have been shown to scale efficiently to large databases by matching short subsequences between reads and database sequences[6–8].

The database itself is critically important for the performance of the diagnostic. If a pathogen that is present in the sample is not present in the database, the matching algorithm will miss the diagnosis. Even a missing variant of a pathogen can lead to a loss in sensitivity, a false negative, or a false positive classification to the wrong variant. On the other hand, inclusion of a pathogen with even a single “contaminated” sequence in the database can generate a false positive diagnosis[9–11]. Sequence contamination usually involves the presence of foreign genomic artifacts due to poor assembly, leading to poor k-mer database construction quality[12, 13].

For this reason, most available clinical metagenomics pipelines utilize a curated database such as National Center for Biotechnology Information (NCBI) RefSeq, a publicly available dataset containing just 18,569 viral sequences. Examples of metagenomic methods and pipelines that utilize RefSeq are Kraken2[8], Centrifuge[14], Centrifuger[15], and Kaiju[16]. Over the past several years there has been a tremendous increase in the number of publicly available viral sequences. The NCBI Virus database, drawing from submissions to NCBI GenBank, now contains approximately 14.9 million sequences[17, 18]. Incorporating these sequences can increase classification sensitivity, since many are additional pathogens and variants not included in RefSeq. NCBI GenBank, however, is not curated, and contains many sequences with inappropriate taxonomic labels and contamination[19]. Therefore, a major effort in clinical metagenomics is to create clean pathogen databases, including the FDA-ARGOS project[20], the Reference Viral Database (RVDB)[21], and the Bacterial and Viral Bioinformatics Resource Center[9, 22]. These efforts rely on assembly-level quality control, semantic filtering of sequence metadata, and redundancy reduction. Each of these efforts requires substantial manual curation and despite producing quality viral databases, they are unable to maintain pace with the large number of sequences submitted to NCBI GenBank each month.

In this paper, we present *Kascade*, an automated database expansion framework for the creation of a contamination-free pathogen database utilizing public datasets, specifically designed for clinical diagnostics. We use a curated database, such as RefSeq or FDA-ARGOS, and a defined set of pathogen targets. We then use the database to evaluate sequences for inclusion into an expanded database. Specifically, we utilize the curated database to evaluate all k-mers from a candidate viral genome sequence and model their effect on prediction of pathogen targets. A sequence is included in the expanded database only if it contains no sequencing artifact contamination and its k-mers are consistent with the predictions of the curated database, meaning that they belong to a closely related taxonomic lineage. Our approach fully automates database construction and database validation. Database validation evaluates the performance of the constructed database against simulated, contrived and clinical samples to verify whether or not the database meets predetermined acceptance criteria. Our approach enables regular updates of the database keeping up with the rapidly expanding public databases.

Both our contrived samples, which are negative nasal-swab matrix spiked with ten respiratory viruses (ZeptoMetrix reference material), and our clinical samples, which are 384 respiratory samples sequenced by metagenomic RNA-seq with assembly-confirmed ground truth (Methods 4.2.3), suggest many genomes of circulating viruses are distant from the ones in RefSeq, even when RefSeq contains a taxonomic representative for a given virus. Additionally, we have found in previous work that RefSeq lacks representation of many viral NCBI taxa [23]. When attempting to naively include more viruses from the NCBI Virus database, we find widespread foreign genome contamination. This finding leads us to contrast our results against an index containing the full GenBank viral database, where new problems in precision and recall appear as k-mers are pushed to spurious taxonomic labels [24]. We show that the reference data, not the classification algorithm, limits detection, and that no algorithmic solutions solve issues inherent in poor data quality.

As a reliable basis for curation we use the RefSeq viral, bacterial, archaeal, fungal, plasmid, protozoa, human, and UniVec sequences. For inclusion into the expanded database, we consider 14,995,729 sequences from NCBI Virus, which represents the complete NCBI Viral NT database as of July 2026. After reducing SARS-CoV-2 to complete, human-host representatives of each Pango lineage and removing sequences assigned to placeholder taxonomy nodes, 5,644,846 sequences enter our curation cascade. Kascade identifies 4,840,407 sequences to be included in the expanded database, resulting in many more sequences from pathogens while remaining contamination-free. We validate our expanded database on both contrived and clinical metagenomic samples, showing dramatically improved recall while maintaining high precision.

## 2 Results

### 2.1 RefSeq database does not contain representatives of circulating viral strains

The RefSeq database is designed to contain the minimal number of non-redundant, representative sequences required to span the phylogeny of common organisms. Thus for Rhinovirus C (463676), a common cause of cold [25] with 63 NCBI taxonomic subtypes, RefSeq contains just two sequences to cover the entirety of its tree: NC_009996.1 and NC_038878.1. The significance of this deficit is illustrated by our clinical metagenomic samples, which reflect currently circulating strains; in this data we observed a virus that closely matches an accession in the NCBI Viral database, MN306035.1, but has almost no overlap with the closest Rhinovirus C strain in RefSeq, NC_038878.1. Using minimap2[26], we illustrate coverage of sample reads to each of the aforementioned sequences from direct alignment (Fig. 1a). For the selected clinical sample, we find zero coverage in NC_009996.1 and minimal coverage in NC_038878.1, while GenBank’s MN306035.1 provides nearly full coverage with high depth. Since alignment to broad swaths of genomes is computationally intensive, we rely on k-mer matching methods to scale to large numbers of reads and reference genomes. We find that the set of k-mers in our selected sample and the Rhinovirus RefSeq references are nearly disjoint; Fig. 1b shows that just 10 k-mers overlap between the RefSeq and GenBank sequences, with our highlighted sample fully captured by k-mers in the GenBank sequence. Despite the limited k-mer overlap between the two Rhinovirus accessions in RefSeq, our sample demonstrates that this curated dataset is insufficient. This lack of coverage leaves the sample’s k-mers unmatched in the database, so reads from the circulating strain go unclassified and the pathogen is missed, producing a false negative.

**Figure 1:**
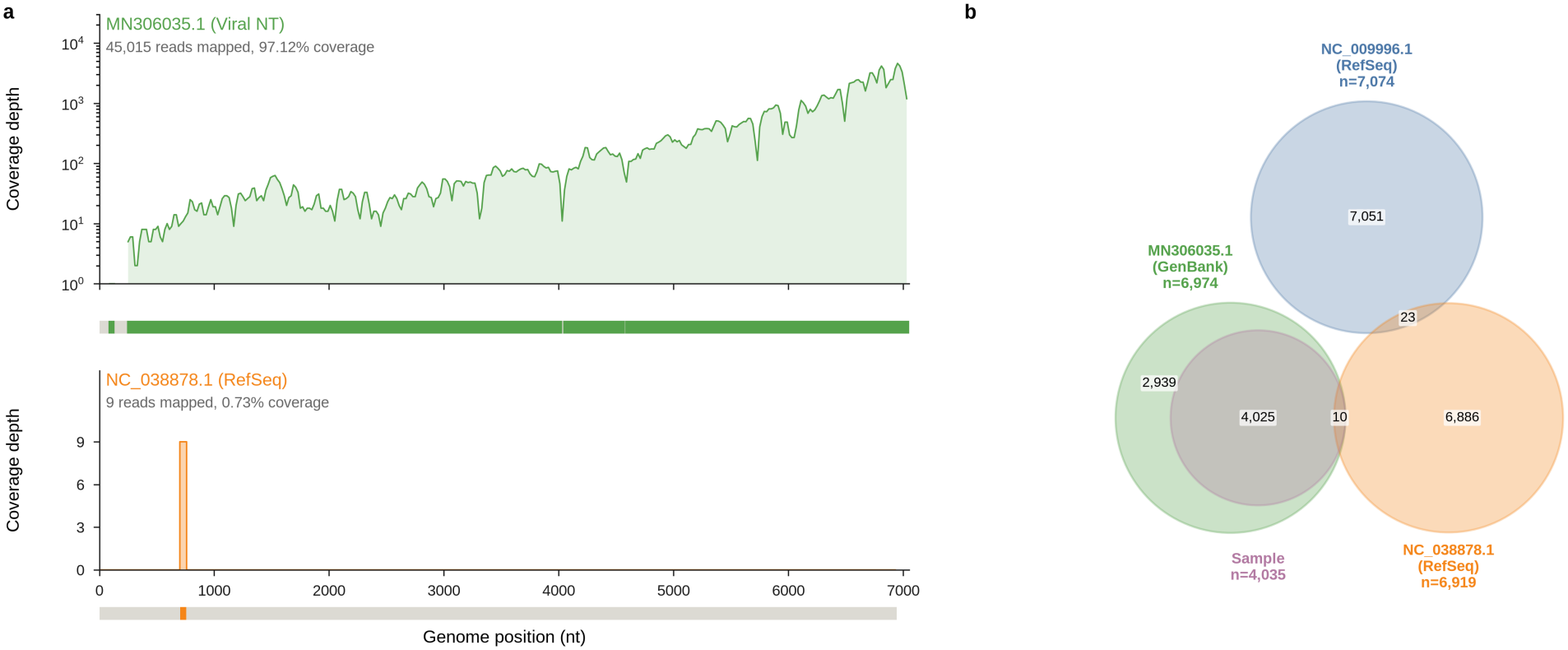
**(a)** Clinical sample G09 (nuquant2-neb) alignment to the Rhinovirus C sequence in GenBank (top) and RefSeq (bottom). **(b)** Overlap of unique canonical 26-mers between the GenBank sequence, the two RefSeq Rhinovirus C sequences, and the unfiltered reads of sample G09. A sample k-mer is included if it matches a reference k-mer, and the remaining non-matching k-mers are omitted in the diagram.

This sample motivates the method presented here. The sequences needed to capture circulating pathogenic strains in the population are not always known in advance. In this case, PCR confirmation of Rhinovirus C prompted a targeted search for these sequences, which revealed that Kraken2 with the RefSeq database insufficiently captured Rhinovirus C and other pathogens. To harness the full power of agnostic metagenomic diagnostics, databases must be less selective with the sequences included to maximize capture of circulating strains. Any method (k-mer-based[8, 27, 28], alignment-based[15, 26], or sketching[29]) relying strictly on genomes from RefSeq will introduce a bias for the few selected genomes in that database, and will underrepresent the taxonomic tree of life.

### 2.2 A single contaminated sequence causes false-positive classifications

A natural approach to increasing coverage of lacking strains is to systematically add all known variants of each virus into the database. Doing so indiscriminately, however, introduces contamination risk. When classifying our clinical samples, we observed an unexpectedly high abundance of Monkeypox in a sample, which would mean co-infection with the respiratory illnesses validated by PCR. On closer investigation, we found Monkeypox hits in nearly every sample in a 96-well batch. Through alignment to each of the Monkeypox accessions we had included in the database, a few sequences stood out for unusual mapping to the tail ends of the references.

Fig. 2 illustrates one of these Monkeypox sequences, OK573016.1, which is present in NCBI Viral NT but absent in RefSeq. Due to poor assembly, the 6,933-nt sequence contains a fragment of the full Monkeypox genome, and we find significant portions of human 18S ribosomal RNA (rRNA) surrounding the true Monkeypox genome (Fig. 2b). An analysis of k-mers shows that of the 6,641 unique 26-mers in the sequence, 5,744 (86.5%) overlap the RefSeq Monkeypox strains. Of the remaining 897 k-mers, 371 are present in our sample. All 371 are human 18S rRNA k-mers, and none are shared with the RefSeq Monkeypox sequences. Inclusion of this sequence causes a false positive in virtually every sample, since human rRNA is prevalent in metagenomic background.

**Figure 2:**
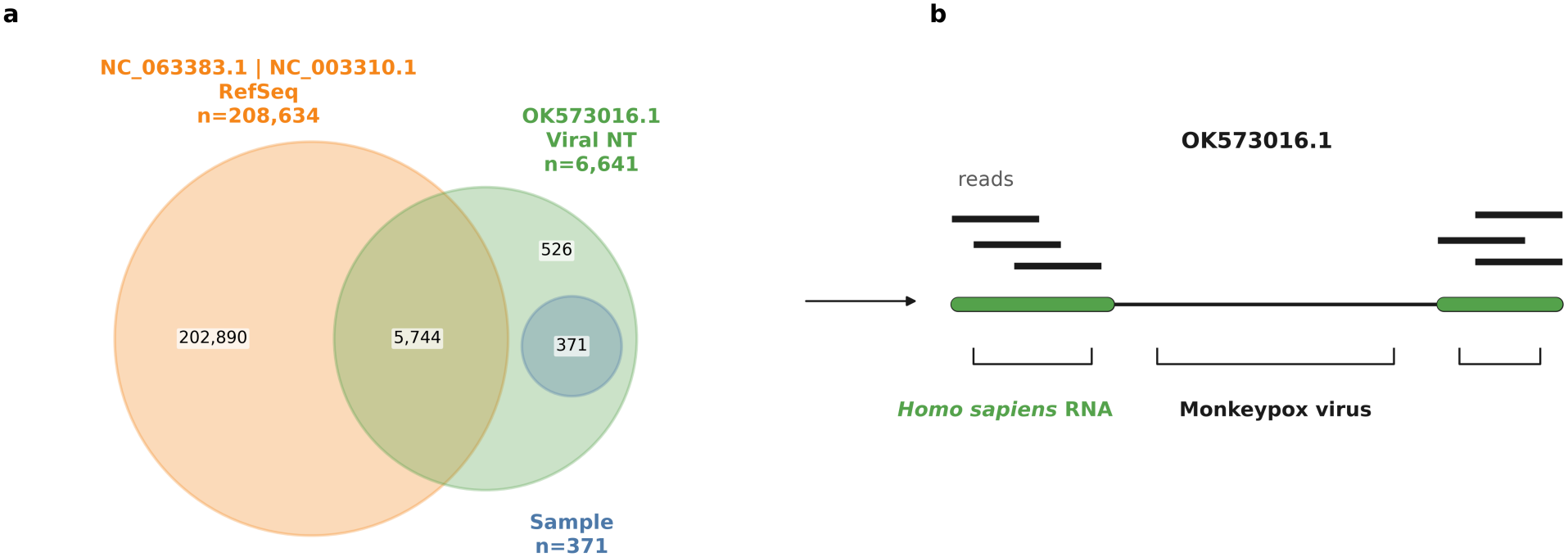
Poorly assembled Monkeypox entry from Viral NT drives false positives. **(a)** Unique 26-mer overlap between RefSeq Monkeypox (NC_063383.1, NC_003310.1), OK573016.1, and the unfiltered reads of sample B06. A sample k-mer is included if it matches a reference k-mer, and the remaining non-matching k-mers are omitted in the diagram. The sample shares no k-mers with RefSeq Monkeypox. **(b)** OK573016.1 is a fragmented Monkeypox genome with human 18S rRNA at both ends, and sample reads map only to these termini.

Because Kraken2 uses lowest-common-ancestor indexing, the k-mers present in both the *Homo sapiens* reference and the contaminated Monkeypox assembly would find their lowest common ancestor (LCA) at the root node (1). However, because of variation in genomes of clinical samples from the reference, we find k-mers from the Monkeypox assembly that escape mapping to the root node and which match host transcripts in the sample. Including such a sequence is therefore a poor trade. If the contaminated region is resolved to the root, the sequence causes no false positives, but it also adds little, because closely related Monkeypox genomes enter the database from Viral NT regardless. If instead the contaminated region diverges even slightly from the human reference, its k-mers are assigned to Monkeypox, and false positives can appear across nearly every clinical sample. Excluding the sequence removes this risk at almost no cost to sensitivity.

Sequence OK573016.1 is only one instance of sequence contamination; we find similar artifacts from poor assemblies across many candidate sequences (Table 1) in the Viral NT database, demonstrating the need for automated methods to detect foreign artifacts in new assemblies. Entries may contain *Homo sapiens* or bacterial contamination, mislabeled sequences, sequencing artifacts, and synthetic constructs that include engineered elements unsuitable for diagnostic classification [30]. Left unaddressed at scale, this contamination injects substantial noise into databases, resulting in both information loss (genomic regions are wrongly perceived as generic) and misleading genomic information (genomic regions and k-mers are labeled incorrectly).

**Table 1:** Examples of problematic sequences identified in NCBI Viral NT and the corresponding steps of the curation pipeline. TPCF denotes the target pathogen compatibility filter (Methods 4.4.1). H/B denotes the human and bacterial contamination filter, and Ann. denotes the annotation filter. A checkmark (✓) indicates that the step removed the record or masked an interval within it; a blank indicates that the step evaluated the record and passed it; and an en-dash (–) indicates that the record never reached the step because it was removed upstream.

| **Accession** | **Title** | **Problem identified** | **TPCF** | **H/B** | **Ann.** | **Mask** |
|---|---|---|---|---|---|---|
| OZ470130.1 | Influenza A virus (A/Michi-gan/45/2015(H1N1)) isolate Respiratory swabs genome assembly, chromosome: MN908947.3 | Deposited as an influenza A H1N1 strain, but the 29,903 bp assembly is SARS-CoV-2. 8,940 of its k-mers resolve to SARS-CoV-2 and the title names the SARS-CoV-2 reference MN908947.3 as its chromosome. | ✓ | – | – | – |
| OZ470129.1 | Human respirovirus 1 isolate Respiratory swabs genome assembly, chromosome: NC_002645 | Deposited as human parainfluenza virus 1, but 13,859 k-mers resolve to human coronavirus 229E and the title names the 229E reference NC_002645 as its chromosome. | ✓ | – | – | – |
| OK573016.1 | Monkeypox virus FDA:FDAARGOS_855 genomic sequence | Human 18S ribosomal RNA occupies both ends of the assembly: positions 1–159 and 6672–6933 match *Homo sapiens* 18S rRNA (NR_003286.4). | ✓ | – | – | – |
| FZ417236.1 | JP 2010537669-A/3: Identifying molecules that modulate protein-protein interactions using protease activated reporters | Filed under human adenovirus 1, but 1,102 of its 1,203 k-mers (91.6%) are *Homo sapiens* and none are viral. |  | ✓ | – | – |
| E01407.1 | Genomic DNA encoding fur gene | Filed under human alphaherpesvirus 3, but 4,557 of its 5,368 k-mers (84.9%) are *Homo sapiens* and none are viral. |  | ✓ | – | – |
| U27645.2 | Stealth virus 1 clone 3B614 | Filed under a cytomegalovirus, but 5,012 of its 5,028 k-mers (99.7%) are bacterial, Kraken2 classifies the record as *Ochrobactrum quorumnocens*, and none of its k-mers are viral. |  | ✓ | – | – |
| PZ702470.1 | Influenza B virus (B/Washington/def2/2015) segment 6 nonfunctional neuraminidase (NA) gene, partial sequence | The full 1,550 bp record is a bacterial 16S ribosomal RNA gene, matching *Bacillus subtilis* 16S rRNA (NR_112116.2). |  | ✓ | – | – |
| V00040.1 | Adenovirus type 7 with human Hinf repeated DNA element inserted | The record title states that a human repetitive DNA element was inserted into the adenovirus sequence. |  |  | ✓ | – |
| QP684635.1 | JP 2024054235-A/3: Recombinant human/bovine parainfluenza virus 3 (B/HPIV3) expressing a chimeric RSV/BPIV3 F protein and uses thereof | A patent sequence from an engineered vaccine construct, deposited under human respiratory syncytial virus. The sequence itself is the RSV F gene (all 1,691 of its k-mers are RSV), so the problem is visible only in the annotation. |  |  | ✓ | – |
| JN798563.1 | Human rhinovirus A strain HRV-A24_p1082_sR439_-2007 polyprotein gene, partial cds | Four intervals totaling 60 bp: two exact 13 bp adapter matches and two 17 bp adapter k-mer matches. |  |  |  | ✓ |

### 2.3 Method overview

Our curation builds on the NCBI RefSeq library, which we assume is contamination free and contains reliable labels for its references. The complete baseline reference library is used to construct a Kraken2 index against which candidate Viral NT sequences are evaluated. To determine whether adding a candidate sequence would compromise classification specificity for clinically relevant pathogens, we define a subset of viral taxa as targets for the clinical metagenomic diagnostic using their NCBI taxonomic-IDs (taxID). Table S1 lists the top-level target pathogens (grouping recognized subtypes under the parent taxon) and the number of RefSeq viral sequences associated with each group, totaling 766 sequences.

For each candidate sequence, we use the baseline index, namely the full, standard RefSeq Kraken2 database (Methods 4.8), to assign every constituent k-mer an LCA position in the taxonomic tree. The resulting LCA assignments are used to estimate whether the addition of the sequence to the index will reduce specificity on target pathogens, by calculating the LCA between the existing assignment and that of the sequence’s assigned label.

The k-mer LCA assignments provide powerful intuition for safely expanding the database. By examining how each k-mer in a candidate sequence maps to the taxonomic tree according to the baseline index, we can identify sequences that introduce new unique (previously unobserved) sequence content while ensuring that no k-mers contradict the curated database. For example, a sequence labeled as one of our target pathogens may share a subset of k-mers with existing RefSeq entries for that taxon while also containing many previously unobserved k-mers; such a sequence is highly desirable for inclusion because it is likely to represent a divergent circulating strain and will increase sensitivity by providing better coverage of clinical variants. In contrast, a non-target sequence containing k-mers of a target sequence conflicts with the curated RefSeq database and will move those k-mers to non-specific LCA mappings. Because we assume the baseline is clean and accurate, such patterns indicate mislabeling or contamination with target pathogen material, and the candidate sequence is therefore excluded.

Sequences that pass this step (Methods 4.4.1) undergo three additional automated cleaning steps. Human and bacterial contamination is removed by screening for any k-mer match to the human RefSeq genome assembly or the rRNA database (Methods 4.4.2) [31, 32]. Adapter and vector contamination is masked using the UniVec database[33], with short fragments (<17 bp) masked directly and longer fragments decomposed into overlapping 17-mers (Methods 4.4.3). Finally, a conservative annotation-based filter employs a large language model (LLM), Gemma-4 26B A4B[34], to evaluate GenBank [17] metadata and remove entries explicitly indicative of low-quality assemblies, chimeras, or synthetic constructs (Methods 4.4.4).

The progressive effect of removal in this cascading pipeline is quantified in Table 2. Adapter and vector masking does not appear in the table, because it replaces matching bases with N in place rather than discarding sequences: it masks 46.4 Mbp (0.30% of bases) across 802,411 sequences (16.6%), mostly as short matches of at most 17 bp, while 9,708 sequences carry contiguous adapter or vector segments longer than a single 17-mer (5.26 Mbp in total). In addition to the standard RefSeq database (see Methods 4.8 for explanation of “standard”), the final clean expanded database retains 4,239,839 target and 600,568 non-target viral sequences, giving the broader representation of viral sequence diversity that clinical metagenomic diagnostics require and that RefSeq alone lacks. The taxonomic composition of the retained Viral NT sequences and their k-mer contribution to the Kascade database are summarized in Fig. S1 and Table S3. The framework is designed to follow FDA guidance on reference-database curation, update protocols, and contamination mitigation for *in vitro* diagnostic next-generation sequencing devices[35] and can be reapplied periodically as new sequences are deposited into public repositories.

**Table 2:** Number of target and non-target viral sequences retained after each step of the Kascade cascading curation pipeline. Target sequences are those whose taxonomic-ID falls within clades of defined pathogen taxa of interest. Non-target sequences comprise all other viral sequences retained at that step. Preprocessing reduces SARS-CoV-2 to complete, human-host genomes and then to representative sequences per Pango lineage and excludes entries assigned to placeholder taxonomy nodes that contain no target taxon. Numbers reflect the July 2026 NCBI Viral NT snapshot and the refined filter parameters used in the current implementation.

| **Viral sequence cascade** | **# Target Sequences** | **# Non-Target Sequences** |
|---|---|---|
| RefSeq Viral | 766 | 17,803 |
| Viral NT | 13,793,692 | 1,202,037 |
| Preprocessing | 4,852,654 | 792,192 |
| Target Pathogen Compatibility Filter | 4,742,027 | 689,484 |
| Human and Bacterial Contamination Filter | 4,514,792 | 644,065 |
| Annotation Filter | 4,239,839 | 600,568 |

To assess the performance of Kascade, we used contrived limit-of-detection (LoD) samples with known spike-in ground truth and clinical samples with assembly-supported ground truth. The evaluation datasets are described in Methods 4.2.3, and the procedures for assigning ground truth and scoring classified reads are described in Methods 4.5. Details on pathogen labels derived from the assemblies for the clinical samples are reported in Table S4.

We make two claims about our data pipeline, and we use the mentioned datasets to test our claims. First, no algorithmic classification advances can overcome deficits in data quantity or quality. Second, to keep pace with rapidly expanding genomic databases, which are themselves a reflection of constantly evolving biology, an automated procedure for reference curation offers a practical way to maintain expanding references.

### 2.4 Data curation outperforms algorithmic advances

To test the first claim, we compare the performance of several metagenomic classification methods using their databases built with RefSeq standard data. This includes Kraken2[8], Centrifuger[15], CLARK[27], Sylph[29], and Kaiju[16]. These methods were tested on both contrived LoD and clinical samples (Methods 4.2.3). Ground truth was defined by the known viral spike-ins for contrived LoD samples and by assembly-supported evidence for clinical samples, with true and false-positive reads assigned as described in Methods 4.5. In Table 3, which shows the read assignments to the Enterovirus (12059) clade from each method, it becomes clear that methods relying strictly on RefSeq data will miss important taxa for clinical diagnostics. Each of these algorithms, whether Kraken2 with LCA indexing, Sylph with sketching, or Kaiju with protein lookups, has advantages and disadvantages depending on the user’s task, but with insufficient reference data, their capabilities collapse on missing taxa.

**Table 3:** Enterovirus (12059) clade read counts by algorithm for clinical sample wells positive with an enterovirus strain.

| **Well ID** | **Kraken2 (standard)** | **Kaiju** | **Sylph** | **Centrifuger** | **CLARK-l** | **Kascade** |
|---|---|---|---|---|---|---|
| D11 | 37 | 1240 | 0 | 166 | 13 | **49869** |
| F01 | 14 | 29 | 0 | 34 | 0 | **1303** |
| F03 | 6 | 162 | 0 | 75 | 6 | **16603** |
| F07 | 0 | 16 | 0 | 5 | 0 | **487** |
| F10 | 13 | 15 | 0 | 30 | 0 | **651** |
| G09 | 15 | 1442 | 0 | 52 | 2 | **40703** |
| H02 | 406 | 1863 | 0 | 89 | 1 | **37673** |
| H12 | 297 | 75 | 0 | 377 | 20 | **1305** |

In Fig. 3, panels (a) and (b) show aggregated read counts for each classification method with its standard reference, either the latest prebuilt database released by its developers or, where none is available, a RefSeq-based database we built (Methods 4.8). For the contrived LoD samples, we find that increasing the reference data with the Kascade pipeline leads to 386% more reads found in influenza B (4.86×) when compared to the reference standard, while matching or improving on the other domains by finding 0.4–15.1% more reads than other methods. The only exception to this is for SARS-CoV-2 where Centrifuger performs 0.1% better likely because other Betacoronavirus sequences pushing k-mers up the tree. On the clinical samples, Fig. 3b shows Kascade finds the most reads for all viruses found in the samples. Kascade performs especially well on Enterovirus, where it classifies 31–189× more reads than the other methods in Fig. 3b, from Kaiju, the runner-up, to Kraken2 standard, while CLARK-l and Sylph classify almost no Enterovirus reads.

**Figure 3:**
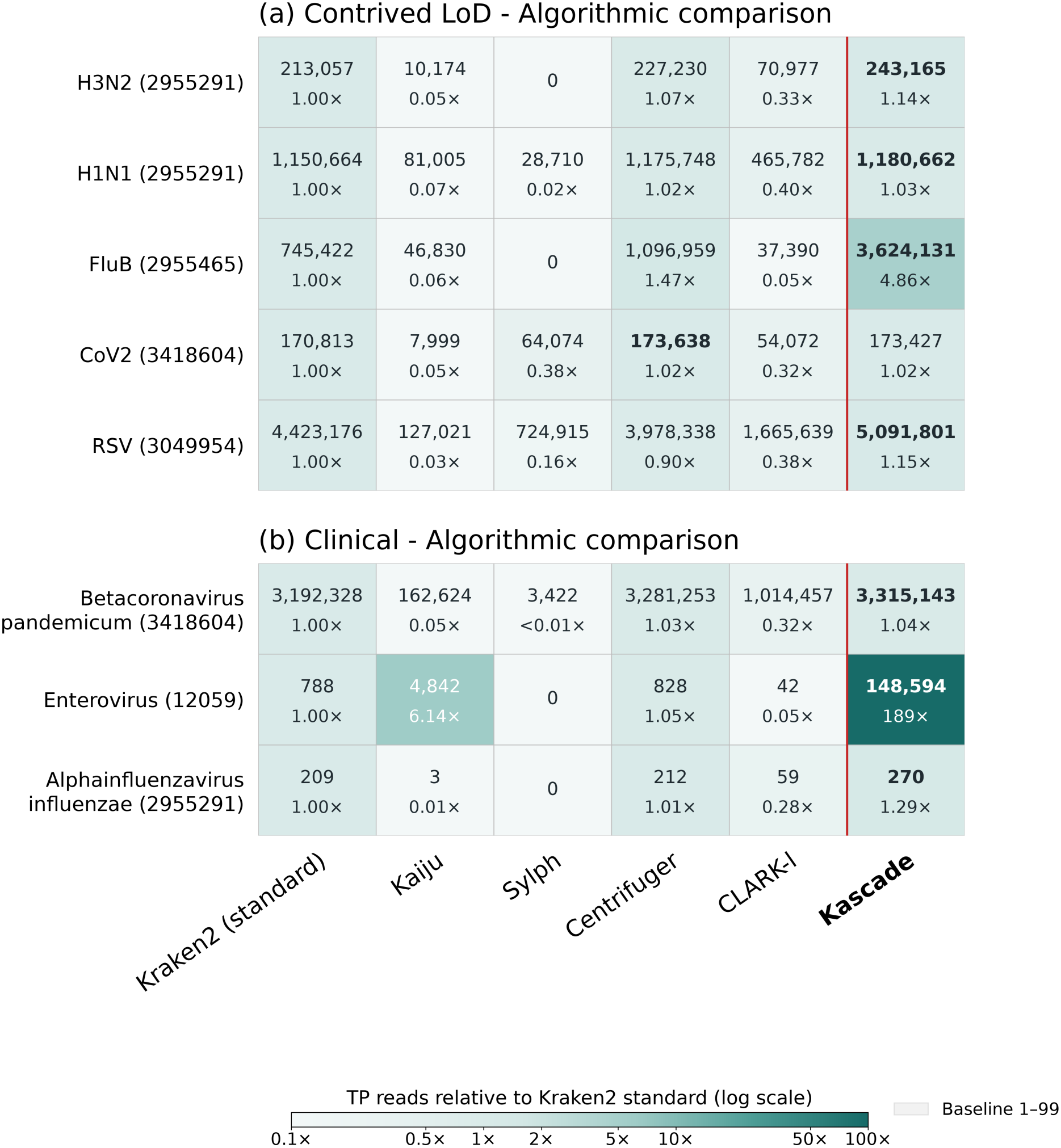
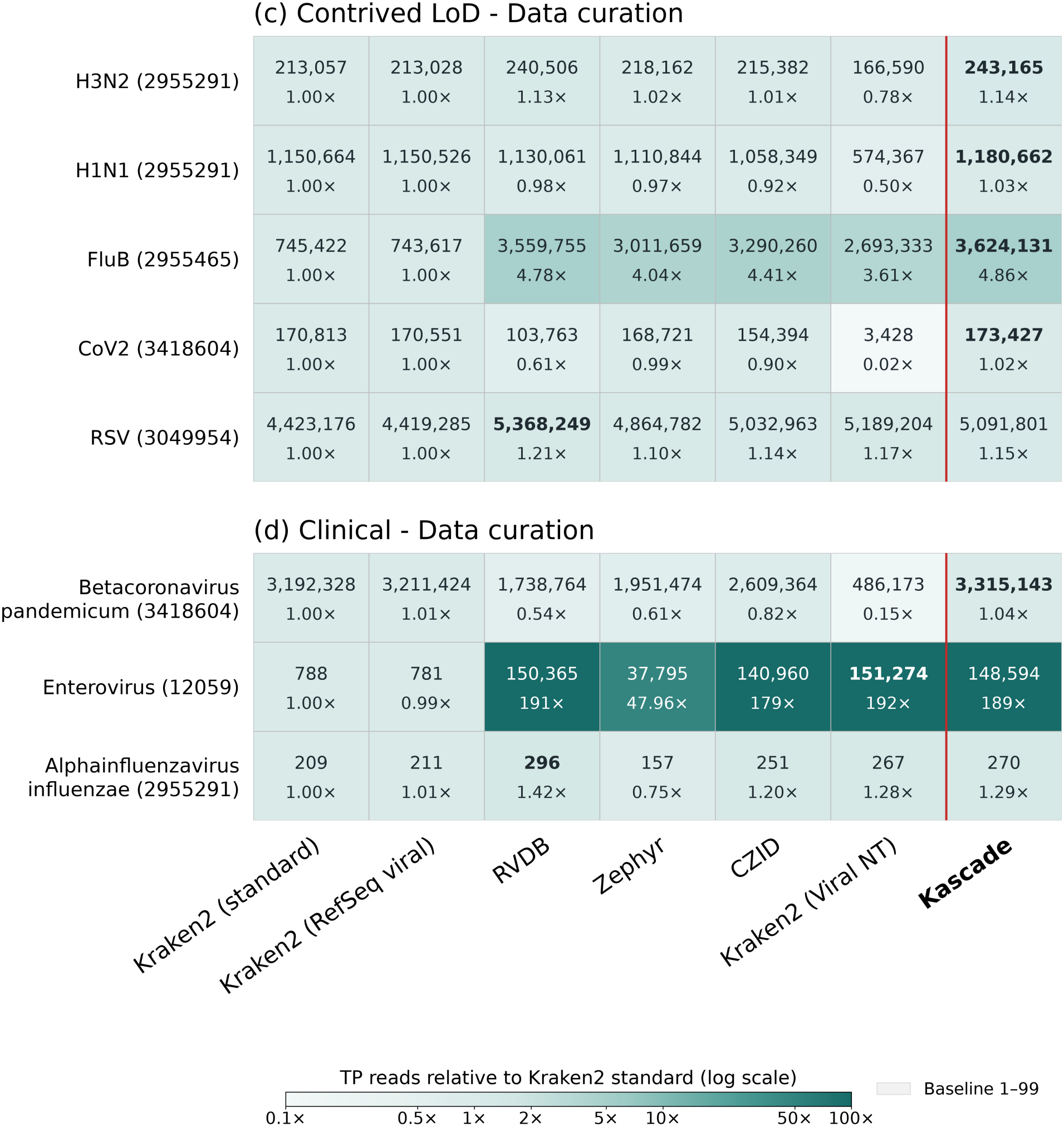
Aggregated read counts across samples for given ground truth taxa clades. Panels (a) and (b) compare classification methods on their standard reference data against the data pipeline, and panels (c) and (d), continued on the next page, compare methods of data curation. Panels (a) and (c) show contrived LoD results, and (b) and (d) show clinical sample classification results.

In Fig. 4, we assess the tradeoff of adding more data to reference datasets, which is the risk of introducing low-quality genomic regions to algorithms. For each set of samples with the same diagnosed pathogen, we record, for each method, the target pathogen with the highest clade count that does not appear within the ground-truth taxonomic tree. Fig. 4a and b show that we do not find false-positive hits beyond the false-positive distribution expected from methods using RefSeq. For example, Kascade’s largest false-positive hit totals 146 reads (*Alphainfluenzavirus influenzae*) on FluB, compared to 1,301 for Centrifuger (*Alphainfluenzavirus influenzae*), 3 for CLARK-l (*Simplexvirus macacinealpha1*), and 397 for Kraken2 standard (*Alphainfluenzavirus influenzae*). While Kaiju and Sylph have the fewest false positives out of all the methods, they also have the fewest true-positive reads classified.

**Figure 4:**
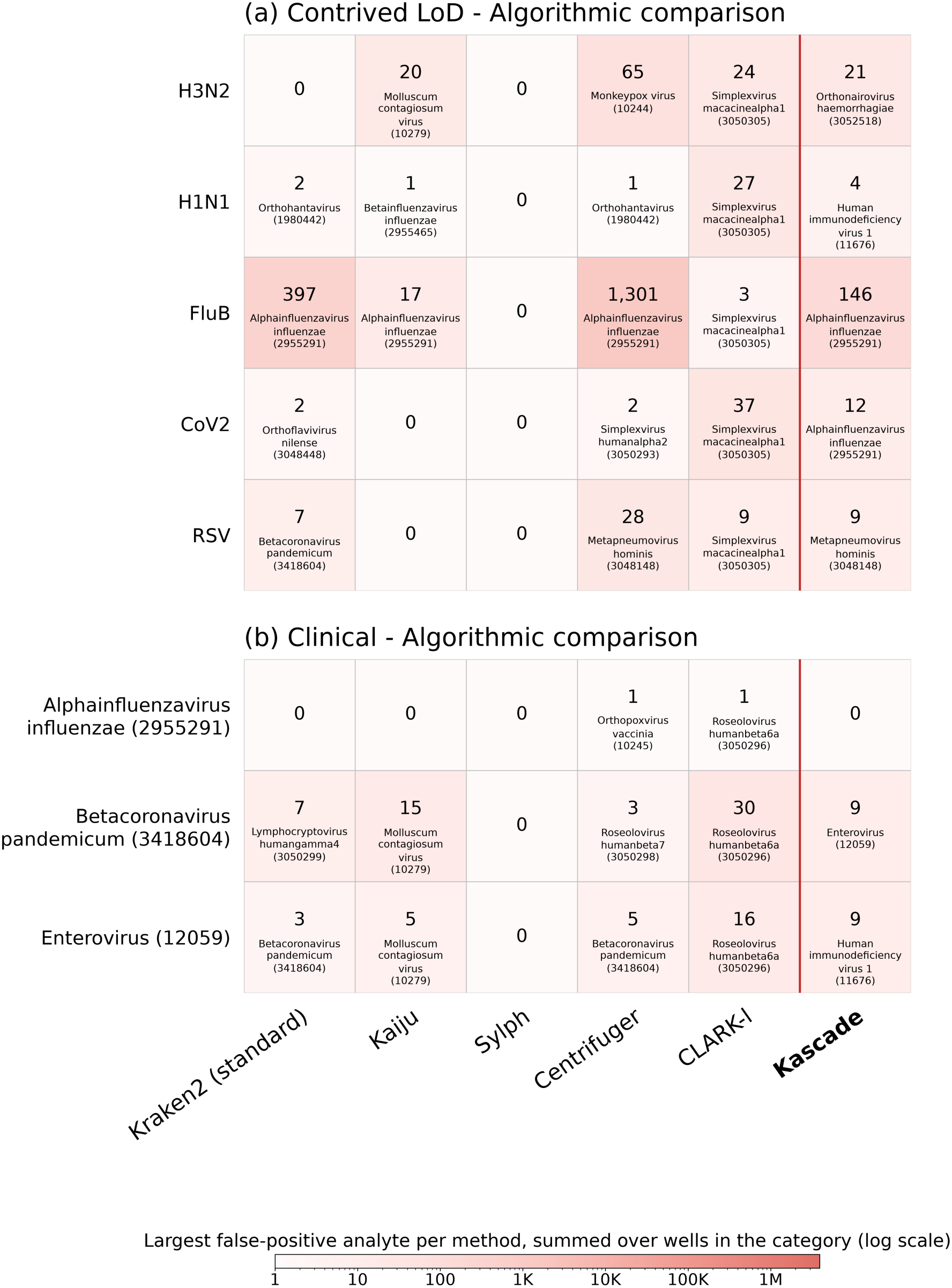
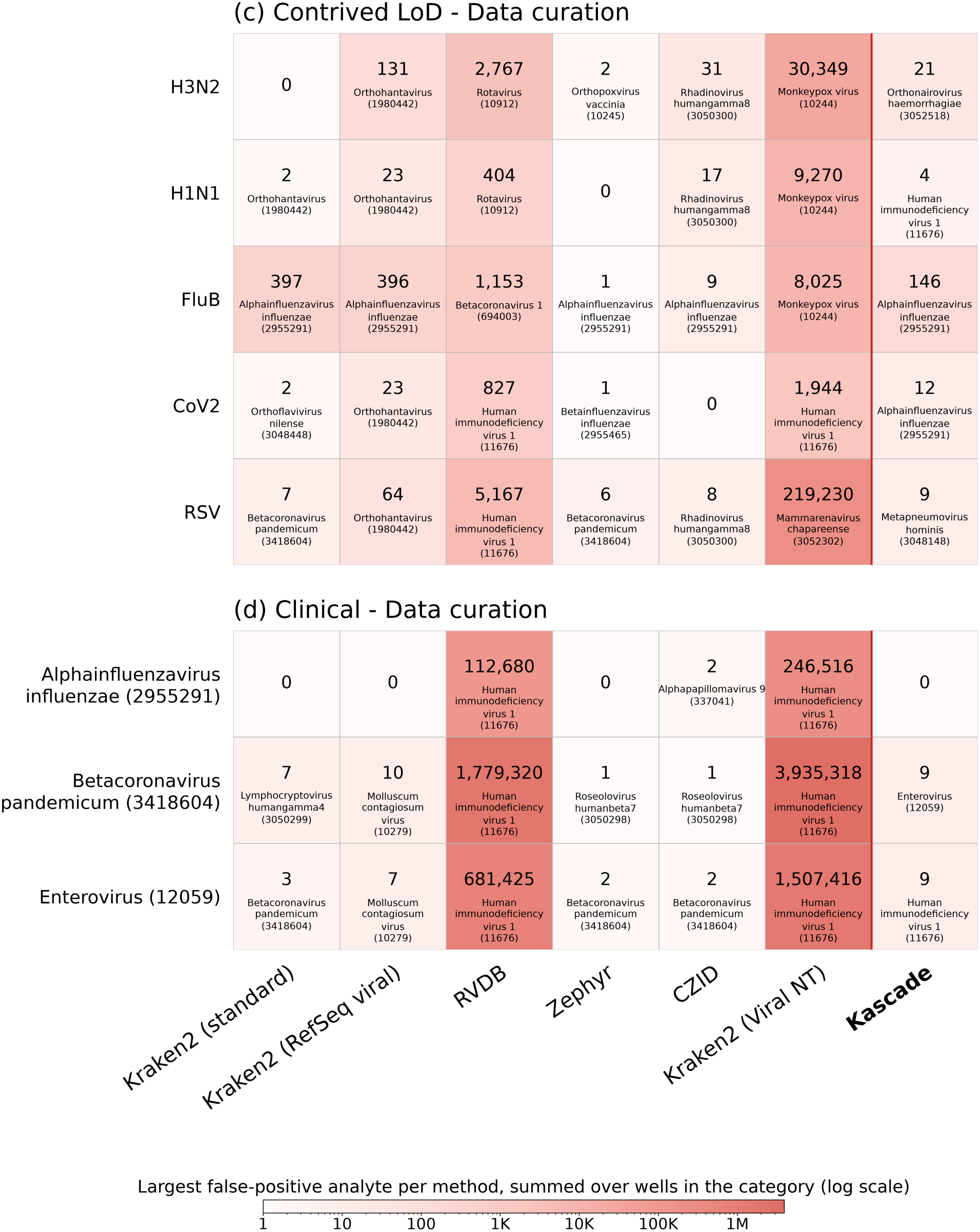
The top false-positive (non-ground-truth) taxa clade read counts per method. The panels are arranged as in Fig. 3: (a) and (b) compare classification methods, and (c) and (d), continued on the next page, compare methods of data curation.

### 2.5 Automated pipeline outperforms alternative data curations

To show the importance of automated curation procedures for growing genomic databases, we aggregate results from existing databases and classification pipelines, and expose the vulnerabilities in their construction. For comparison, we built several Kraken2 databases on the following reference datasets: RefSeq viral, RefSeq standard, RefSeq standard plus unfiltered Viral NT, and the clustered RVDB accessions (Methods 4.8). We also ran two clinical metagenomic pipelines, Zephyr[36] and CZID[37, 38], on each of our test datasets. Both draw on GenBank-scale references. Zephyr indexes all GenBank and RefSeq vertebrate infecting virus genome assemblies, and CZID searches the full NCBI nucleotide (nt) and protein (nr) databases. Both pipelines control false positives at classification time by aligning every sample’s reads to these references. The comparison therefore contrasts handling contamination once at database construction, as in Kascade and RVDB, with handling it for every sample at classification time, as in Zephyr and CZID.

Using only RefSeq viral, we find slightly higher sensitivity than RefSeq standard with Kraken2 on the clinical SARS-CoV-2 and influenza A specimens, since fewer k-mers from viruses are pushed up the tree, though the two databases remain within 1% of each other across all samples. When we add the entirety of the unfiltered Viral NT database to RefSeq standard, on the other hand, we obtain 192× more read hits for the Enterovirus clade, but lose specificity on SARS-CoV-2 and the influenza A subtypes, where mislabeled sequences move k-mers up the taxonomic tree. SARS-CoV-2 hits fall to 0.02× and 0.15× of the standard count in the contrived LoD and clinical samples, while H1N1 and H3N2 fall to 0.50× and 0.78× (Fig. 3c and d).

Additionally, we find a significant number of false-positive hits in the unfiltered Viral NT database, with spurious Monkeypox virus and HIV-1 assignments reaching hundreds of thousands to millions of reads. In contrast, Zephyr, CZID, and Kascade tend to have false-positive hits around single digits to low double digits, showing that we cannot naively scale reference datasets without introducing significant false positives. Kascade maintains a high number of hits per specimen, recovering 189× the standard count for Enterovirus and 4.86× for influenza B, without the SARS-CoV-2 losses observed with Viral NT. Its largest false-positive clade remains in the same low range as those of the curated pipelines, as Kascade systematically avoids adding sequences that could reduce k-mer information, which we use as a proxy for contamination and poor assembly quality.

RVDB, which is a more meticulous and manual curation, improves dramatically on recall for Enterovirus and influenza B, but dramatically increases false positive hits to HIV, as exhibited in Fig. 4c and d, much like the Viral NT expanded Kraken2 database. Zephyr and CZID, though they improve on RefSeq standard with Kraken2 significantly for influenza B and Enterovirus (*∼* 4× on influenza B, 48× and 179× respectively on Enterovirus) and minimize false positives, rely on meticulous alignment against GenBank-scale references, together with assembly in CZID, to avoid counting spurious reads. This leads to fewer reads accurately assigned, with Zephyr and CZID recovering only 0.61× and 0.82× of the RefSeq standard count on the clinical SARS-CoV-2 sample. CZID and Zephyr also have significant runtime costs since both pipelines perform alignment against a large set of genomes. In Table 4 we see that Kascade is able to analyze a clinical sample over 19× faster than CZID and 52× faster than Zephyr. An automated pipeline for filtering and masking sequences, such as with Kascade, significantly improves speed and recall while maintaining precision and avoiding the need for costly alignment and assembly procedures.

**Table 4:** Average time taken to classify a clinical sample for each pipeline.

| **Method** | **Average Time (minutes)** |
|---|---|
| Kascade | 0.54 |
| CZID | 10.50 |
| Zephyr | 28.31 |

### 2.6 Regression validation and release testing of Kascade

To determine whether database expansion preserved target sensitivity without introducing excessive false-positive assignments, we evaluated the candidate Kascade database on the regression-validation and held-out release-testing partitions (Methods 4.6). The database passed every dataset in both partitions on its first build, so no accession-specific exclusions were required (Table 5). Every evaluable contrived LoD and positive clinical sample was detected.

**Table 5:** Results of database regression validation and release verification. Samples were assigned to regression validation and release verification sets/held-out test sets using a stratified random 60:40 split. Both were evaluated using the same criteria described in Methods 4.6. Overall pass counts samples that meet every criterion. TP pass counts samples in which every expected target pathogen is detected (at least 95% of read pairs as true positives for in silico inclusivity samples; more than ten true-positive reads for contrived LoD and clinical samples). FP pass counts samples in which every unexpected target pathogen stays below the false-positive threshold (fewer than 1% of read pairs for in silico samples; fewer than ten reads for contrived LoD and clinical samples). The TP pass column counts only samples with an expected pathogen. Contrived LoD negative controls and negative clinical samples have none, so they are evaluated for false positives only and do not enter that column.

| **Dataset** | **Partition** | **Overall pass** | **TP pass** | **FP pass** |
|---|---|---|---|---|
| In silico Inclusivity | Regression validation | 310/321 (96.6%) | 312/321 | 317/321 |
|  | Release verification | 206/210 (98.1%) | 207/210 | 209/210 |
| In silico Exclusivity | Regression validation | 5287/5319 (99.4%) | – | 5287/5319 |
|  | Release verification | 3530/3546 (99.5%) | – | 3530/3546 |
| Contrived LoD | Regression validation | 103/107 (96.3%) | 101/101 | 103/107 |
|  | Release verification | 69/71 (97.2%) | 65/65 | 69/71 |
| Positive clinical | Regression validation | 55/57 (96.5%) | 57/57 | 55/57 |
|  | Release verification | 38/38 (100.0%) | 38/38 | 38/38 |
| Negative clinical | Regression validation | 118/119 (99.2%) | – | 118/119 |
|  | Release verification | 75/78 (96.2%) | – | 75/78 |

All failing samples failed on false-positive assignments or on the share of on-target reads. In the contrived LoD and clinical datasets, failures were confined to small numbers of reads assigned to an unexpected target, namely 18–52 reads assigned to influenza A in the most concentrated influenza B samples, 11–13 reads in 2 influenza A H3N2 samples, and 10–20 reads assigned to HIV-1 or *Mastadenovirus* in clinical samples, with one negative swab carrying 261 *Orthohantavirus* reads. The influenza A assignments in influenza B samples occur between related viruses of the same family, *Orthomyxoviridae*. In the four failing samples, about one in 14,000 to 37,000 influenza B reads was placed on influenza A, so these assignments exceed the ten-read threshold only in the most concentrated samples. Such cross-assignments can be corrected when making diagnostic calls, but we report the data without this correction for completeness.

In the in silico datasets, 48 of 8,865 exclusivity samples (0.54%) and 15 of 531 inclusivity samples failed, almost all because reads were assigned to a target in the same genus as the simulated species. Closely related species share most of their k-mers, so the assignment of a read between them is decided by a few k-mers. In these samples, those were k-mers created by simulated sequencing errors, or k-mers left unmasked in one genome but masked in its relative, because low-complexity masking [39] of the reference depends on the surrounding sequence context. Taxonomy also contributes. The six hepatitis delta virus genotypes recently elevated to species (*Deltavirus japanense*, *taiwanense*, *togense*, *carense*, *senegalense*, and *cameroonense*) account for 18 exclusivity failures. Their reads are assigned to the target node “Hepatitis delta virus”, which carries the generic label of Viral NT isolates of every genotype. A further 9 exclusivity failures and 3 inclusivity failures involve targets named by legacy NCBI nodes filed under “unclassified” placeholders (“Human astrovirus”, “Human bocavirus”, “Bufavirus-3”, “Vesicular stomatitis virus”)[40], which overlap the ICTV-named species from which the reads were simulated. We return to these taxonomy inconsistencies in the Discussion (Section 3).

## 3 Discussion

RefSeq provides a curated foundation for taxonomic classification but captures only a fraction of the sequence diversity available in public archives, with just 18,569 viral sequences of 14.9 million in the Viral NT database (Table S3). In contrast, NCBI Viral NT contains many sequences and k-mers absent from RefSeq, including variation from strains that may be more closely related to strains circulating in patients. This additional diversity can improve detection sensitivity, but careless database expansion can also introduce errors from public submissions. Reference database construction is therefore a moving-target problem. Pathogen populations continue to diverge from previously known strains, while sequence archives accumulate both informative variation and new sources of error. A static database may gradually lose coverage of circulating strains, reducing classification performance over time. For that reason, a central contribution of this work is the release framework itself. Rather than producing a single static database, the automated Kascade workflow is designed to process quarterly Viral NT snapshots, build versioned databases, and require each build to pass held-out validation before release.

The resulting database from our cascading pipeline allows us to improve performance without modifying the underlying algorithm or having complicated classification procedures at runtime. Many current approaches to increasing sensitivity and precision rely on alignment, which adds a per-sample cost. Reads must be extended and scored against references, whereas a k-mer classifier performs a single lookup per k-mer. In our benchmark, this amounted to a 19–52-fold difference in per-sample runtime (Table 4). Pipelines that align against GenBank-scale references, such as Zephyr and CZID, must also index a reference that grows with every release. NCBI Virus alone already holds about 14.9 million sequences and grows every month. Another major benefit of curation, as opposed to runtime fixes such as with Zephyr and CZID, is that the datasets are transferable to any method. We can build a Kaiju, CLARK, Kraken2, or Centrifuger database with the same data curation as presented in this paper and expect similar or better performance than the CZID or Zephyr pipelines without the costly extra runtime steps.

Our approach has limitations. The compatibility filter is constructed around a defined panel of target taxa, and our results do not establish classification accuracy for organisms outside this panel. The filter may miss chimeric or mislabeled sequences containing regions from closely related taxa that do not push their k-mer assignments outside the target lineage but still move assignments toward higher taxonomic ranks and reduce species-level or subtype-level resolution. The annotation-based filter identifies only quality concerns expressed in the submitted metadata, while background depletion and adapter masking rely on known contaminant sequences and may not capture uncharacterized contaminants.

Part of the validation failures reflects the reference taxonomy rather than quality of the database. NCBI Taxonomy is adopting the ICTV binomial species names[40], and during this transition legacy nodes persist next to the new species. Hepatitis delta virus genotypes 2 and 4–8 are now separate *Deltavirus* species, while Viral NT isolates of every genotype remain labeled with the generic “Hepatitis delta virus” node beneath *Deltavirus italiense*, and nodes such as “Human astrovirus”, “Human bocavirus”, and “Vesicular stomatitis virus” sit under “unclassified” placeholders beside ICTV species that describe the same or overlapping viruses. A read can therefore be assigned to a biologically correct virus and still be scored as a false-positive, and a target panel defined on legacy nodes can miss, or double-count, the species that replaced them. Target panels and evaluation rules should be defined against a fixed taxonomy snapshot and reconciled with these legacy nodes as the reclassification proceeds.

Extending our approach to bacterial pathogens raises additional challenges. Closely related bacteria share many conserved regions[41, 42], and horizontal gene transfer can move accessory genes and mobile elements across taxonomic boundaries[43]. These features are especially challenging for short-read data because mobile regions may lack sufficient context to associate them with their bacterial hosts[44]. This ambiguity can increase the risk of false-positive classifications. Dedicated validation across diverse bacterial taxa would therefore be required before extending the diagnostic claims of this study to broad bacterial pathogen detection.

Future work should extend database curation beyond predefined target taxa and known contaminant references by using sequence similarity and phylogenetic evidence to identify potentially mislabeled or anomalous records. However, this will require careful treatment of ambiguous and unranked taxa because the NCBI Taxonomy does not directly represent evolutionary distance[45]. Complementary improvements at classification time include statistical re-estimation of read assignments to more accurate taxonomic groups and selective realignment of reads supporting uncertain pathogen signals. These methods could provide additional gains in sensitivity and reductions in false-positive assignments. However, their practical value depends on achieving these gains without substantial computational overhead, especially in diagnostic settings processing large numbers of patient samples each day.

Beyond its application to clinical metagenomic diagnostics, this work illustrates both the value and the fallibility of public genomic sequence collections. As reference archives and circulating pathogen populations continue to change, reliable clinical metagenomics will depend not only on improved classification algorithms but also on reference databases that are curated, validated, and updated at a comparable pace.

## 4 Methods

We propose a cascading curation framework, illustrated fully in Fig. 5, that uses well-validated sequences to expand database coverage while systematically maintaining diagnostic accuracy.

**Figure 5:**
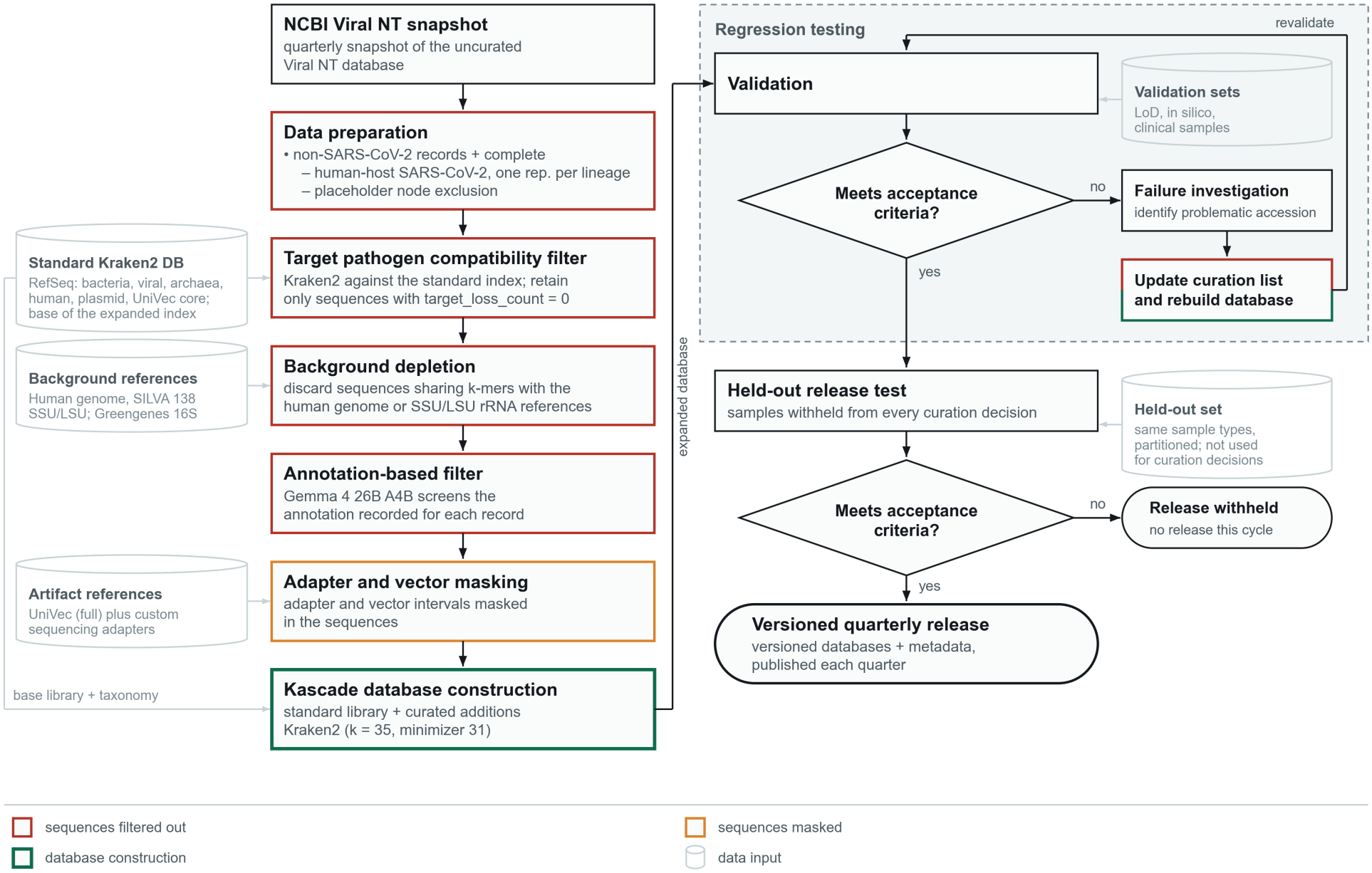
Curation pipeline for expansion of a clinical metagenomic reference database from NCBI Viral NT

### 4.1 Clinical specimens and ethical approval

This study used de-identified clinical specimens, and their use was approved by the UCLA Medical Institutional Review Board 1 under protocols IRB-22-1890 and IRB-25-2422.

### 4.2 Data sources

#### 4.2.1 Taxonomy and target taxa

All taxonomic assignments resolve against a single frozen snapshot of the NCBI Taxonomy (nodes.dmp, names.dmp, merged.dmp, and the nucl_gb, nucl_wgs and dead_nucl accession2taxid dumps). A sequence is a target if and only if its taxID lies under the target clades, taken after forwarding each taxID through merged.dmp.

#### 4.2.2 Reference sequence libraries

The Kascade index is not viral-only. Its base is the RefSeq database, comprising the RefSeq archaea, bacteria, fungi, protozoa, viral, plasmid, UniVec, and human libraries. The curated Viral NT sequences are added to that library, and the Kraken2 index is built with default Kraken2 parameters. The sequence and minimizer composition of the resulting Kascade database is reported in Table S3.

#### 4.2.3 Evaluation datasets

We used eight datasets to evaluate classification accuracy: two contrived LoD datasets, four clinical datasets, and two computationally generated datasets for inclusivity and exclusivity testing. The first contrived LoD dataset was prepared from ZeptoMetrix reference materials for five respiratory viruses (Influenza A H3N2, SARS-CoV-2, Influenza A H1N1, Influenza B, and RSV-A). The second contrived LoD dataset contained human coronavirus 229E, human adenovirus, human parainfluenza virus 1, rhinovirus, and human metapneumovirus. In each dataset, the five viruses were individually spiked into a negative nasal swab matrix at six serial 1:5 dilutions in triplicate (N=18 per virus), alongside six unspiked negative-control samples. The four clinical datasets each contain 96 samples: three nasal swab plates and one saliva plate.

The contrived LoD and clinical samples were processed through the SwabSeq metagenomic RNA sequencing (RNA-seq) assay. Libraries for both contrived LoD datasets, two of the swab plates, and the saliva plate were prepared with the Revelo RNA-Seq High Sensitivity kit (Tecan Genomics, REF 30184204) according to the manufacturer’s protocol, which suppresses ribosomal and globin transcripts by selective priming during cDNA synthesis and amplifies cDNA by Single Primer Isothermal Amplification (SPIA) before library construction, with 10 cycles of library amplification. Libraries for the third swab plate were prepared with the NEBNext Single Cell/Low Input RNA Library Prep Kit for Illumina (NEB #E6420) according to the manufacturer’s low-input protocol, with 13 cycles of cDNA amplification and 12 cycles of library enrichment PCR. All libraries were sequenced on an Illumina NextSeq 2000 as 2 × 51 bp paired-end reads.

Both in silico evaluation sets were simulated with ART[46] from the unmasked RefSeq Viral sequences, using the built-in HiSeq 2500 (HS25) error profile at three read configurations: 2×150 bp and 2 × 50 bp paired-end, and 1 × 100 bp single-end. HS25 was used throughout because it is the only ART built-in profile for an instrument that runs all three read lengths, so differences between configurations reflect read length and pairing rather than a change of error model. Each sample contains 100,000 read pairs (100,000 reads for the single-end configuration). Paired-end libraries use a mean fragment length of 350 bp (standard deviation 50 bp), reduced for references shorter than 450 bp. Every sample is generated independently under each configuration, so each taxon is represented three times.

The inclusivity dataset was generated from target RefSeq sequences and used to determine whether database expansion preserved assignment to the expected taxon. For segmented viruses belonging to *Orthomyxoviridae*, *Bunyavirales*, or *Reovirales*, all genome segments are included. For non-segmented species, up to ten RefSeq accessions are selected at random.

We additionally constructed an exclusivity dataset from non-target viral species in RefSeq Viral that share a genus, family, or order with a target. A species is eligible if it is not a target, has no target as an ancestor or descendant, and has no placeholder node in its lineage. Each species was assigned to its closest shared rank (same genus; same family but not genus; same order but not family). Rather than sampling a fixed number, we retain every eligible species, giving 744 same-genus, 1,339 same-family and 872 same-order neighbors. A neighbor may serve several targets, and is simulated once. Read pairs were generated from a single randomly chosen RefSeq accession per species, or from all genome segments for segmented taxa, using the same ART[46] configuration as the inclusivity samples.

Reads from each dataset were input into classifiers as raw, gzipped FASTQ without quality trimming, adapter removal, or host filtering. The ground-truth labels for each set of reads are described in Methods 4.5. The data in Section 2.4 and Section 2.5 (Table 3, Fig. 3, Fig. 4) reflect the first contrived LoD dataset and the NEB-prepared swab plate for benchmarking purposes. The data in Methods 4.6 reflect results across all eight datasets for Kascade validation testing.

### 4.3 Database preprocessing

A large share of records is deposited under placeholder taxa, such as unclassified X, unidentified X, and environmental samples. The sequences themselves may be high quality but carry misplaced labels. This can be problematic because a taxon that names no species or subtype still absorbs the k-mers that would otherwise be diagnostic of one, and every read carrying them resolves to the LCA, which is a higher taxon at the genus or family level. This collapses species- and subtype-level resolution. We therefore exclude any sequence whose assigned taxon lies at or beneath a placeholder node that includes no panel target taxa anywhere in its subtree.

With the July 2026 snapshot of NCBI Viral NT, we assess 13,793,692 target-associated and 1,202,037 non-target sequences. The vast majority of the repository is consumed by SARS-CoV-2 (2697049), 9,208,295 entries (approximately 61.4% of the total entries, taking up 93.5% of the sequence bases). These records are highly redundant, with within-lineage pairwise identity averaging 99.97% (a mean of 7.7 nucleotide substitutions between two genomes of the same Pango lineage, measured from the Nextclade calls described below). We therefore subsample SARS-CoV-2 to representative sequences per Pango lineage[47], which preserves their diversity. After removing incomplete genomes, sequences from non-human hosts, and accessions tied to placeholder nodes, we run Nextclade[48] on the remaining SARS-CoV-2 sequences to obtain a variant feature matrix in Wuhan-Hu-1 coordinates [49]. No multiple sequence alignment is performed. We only keep variants carried by at least 1% of a lineage’s sequences, and by at least two sequences to mitigate sequencing errors. Per Pango lineage[47], we greedily choose the smallest subset that covers all the genotypes within its lineage.

### 4.4 Database filtering

#### 4.4.1 Target compatibility filter

Many sequences in the Viral NT database have incorrect, non-specific labels, or contain contamination from species other than the one given by their sequence-ID to taxID label. Because of lowest-common-ancestor indexing, these errors push k-mers up the taxonomic tree, often to the root (1) node.

To mitigate this issue, we estimate the effect that including a sequence will have on the Kraken2 index. Because we have the sequence’s taxID match, we can calculate the LCA between each k-mer in a candidate sequence and the sequence’s given ID. This LCA outcome shows where the k-mer would be placed in the future Kraken2 index, assuming no other sequences were added with the same unseen k-mers. This shows how many existing k-mer assignments the sequence would change if it were included. In particular, we look at the following metrics: the number of unclassified k-mers, the number of masked k-mers, and the number of k-mers with an LCA that would move it higher in the tree than its current taxID. We additionally track the number of k-mers moved to nodes outside of our target set of taxIDs.

We use a standard Kraken2 database (Methods 4.8) to classify each Viral NT sequence. We choose to filter out any sequence that moves more than 0 k-mers away from a target node. This minimizes information loss from our targets of interest in a single build. Still, since we assess the movements independently of the other candidate sequences, the previously unobserved k-mers (classified by Kraken2 to taxID 0) pose contamination risk. This risk is mitigated by the subsequent cascade of filters.

#### 4.4.2 Removal of human and bacterial contamination

The presence of human segments or ribosomal RNA in a viral assembly is strong evidence that the sequence is either contaminated, misassembled, or derived from an incompletely depleted library. Every candidate sequence is screened against the RefSeq human reference genome assembly (GRCh38.p14, GCF_000001405.40)[50, 51] and four rRNA references.

For broader rRNA coverage we combine four references: the SILVA small subunit (SSU) set[31], Greengenes[32] and RDP[52] for 16S, and the SILVA large subunit (LSU) set for 23S and 28S. All screens are run with Kraken2, and the entire sequence is discarded if any single k-mer matches to any k-mers in the database. It is possible that a few genuine sequences are removed this way, such as genomes carrying captured host genes and transducing phages.

#### 4.4.3 Adapter and vector masking

As the reference library of contaminant sequences, we used UniVec[33], a curated database of common cloning vectors, adapters, and other laboratory contaminants. Artifact sequences are divided into two categories: short fragments (<17 bp) and longer fragments (*≥*17 bp). Short fragments are stored directly because they can only match through exact substring comparison, while longer fragments are decomposed into overlapping 17-mers to handle partial matches. Matched regions are replaced with Ns.

#### 4.4.4 Annotation-based filtering

Looking at the sequence alone is sometimes not enough to tell whether a record is problematic. A low-quality assembly, a chimera, an unverified submission, or an engineered or synthetic construct can look like a legitimate genome at the k-mer level, so the sequence-based filters and masks have nothing to act on. The annotation of such a record, however, often states the problem directly, which covers this blind spot with a second, independent source of information. Because annotations are written in unstructured natural language, we read them with an LLM. The accession and title of each record in the NCBI Virus metadata table were given to the model (google/gemma-4-26B-A4B)[34]. A fixed instruction prompt directs the model to act as a genomic data quality filter and to answer with one of two decisions, keep or remove. Inference runs offline in batches with the vLLM[53] engine. Because every query begins with the same instruction prompt, vLLM’s prefix caching reuses that shared prefix across queries and substantially reduces inference time.

During each quarterly update, only records that are new or have changed since the preceding Viral NT snapshot are evaluated by the LLM. Filtering outcomes for previously evaluated, unchanged records are cached and reused, avoiding repeated inference over the complete archive. The model checkpoint, tokenizer, prompt, and inference parameters remain fixed across database releases to ensure consistent filtering. Inferences runs on a single NVIDIA H100 NVL (94 GB VRAM) to process metadata entries efficiently in parallel.

### 4.5 Ground truth assignment and evaluation framework

Ground truth was defined separately for the contrived LoD and clinical evaluation datasets described in Methods 4.2.3. Contrived LoD samples were prepared by spiking ZeptoMetrix reference material of a known target virus into a negative nasal swab matrix, so the expected pathogen is known by design. Clinical ground truth is defined by assembling sample reads using MEGAHIT[54] and using minimap2 [26] (minimap2 -c -x asm20 -I 20G -U 1000000,2000000) to align the resulting contigs against RefSeq and filtered Viral NT sequences. A target pathogen is considered present when at least one contig of 200 bp or longer aligned to a corresponding reference sequence with at least 80% nucleotide identity. Samples with qualifying contig evidence for one or more target pathogens were labeled positive for the corresponding pathogens.

Because contig assembly may not detect real low-abundance viral signals, clinical and contrived LoD samples were additionally examined using read-level alignments. Reads were aligned against the same reference library using minimap2 [26]. Alignments were retained when at least 45 bp (out of 50 bp) aligned with at least 95% nucleotide identity. The two mates of a read pair were treated as a single fragment. A fragment supported a target only when all of its alignments mapped to that target. Fragments with alignments spanning different targets were considered ambiguous and did not support an individual target.

For each target with at least three supporting fragments, the reads were realigned to the reference accession that provided the greatest breadth of coverage. Following the criterion described by Miller et al.[55], we calculated the number of non-overlapping read placements along the selected reference. Any target that was not already labeled positive, but had supporting reads covering at least three non-overlapping regions was considered inconclusive.

The clinical samples were then divided into a positive and a negative set. A sample was positive when at least one target pathogen was supported by a qualifying contig. A sample was negative only when no contig aligned to any target pathogen and no read fragment aligned to any target pathogen under the read-level criteria above. Samples with read-level evidence of a target pathogen but no qualifying contig have no reliable label and were placed in neither set. Of the 384 clinical samples, 95 were positive and 197 negative.

For samples with an expected pathogen, the taxonomic lineage of each read assignment was traversed toward the root. A read was considered a true positive if the expected taxon occurred along this lineage. A read was considered a false positive if the first target taxon encountered was not the expected taxon. Read assignments whose taxonomic lineages did not include any target taxa were excluded from the true and false positive counts because off-panel taxa were outside the scope of the evaluation. Reads assigned to an inconclusive target or its lineage were counted as neither true nor false positives.

### 4.6 Database validation and release testing

Inspired by continuous integration and continuous delivery (CI/CD) practices in software engineering [56], we treat each quarterly database update as a versioned build that must pass regression validation and held-out release testing before release. The eight evaluation datasets described in Methods 4.2.3 are partitioned using a stratified 60:40 split into regression-validation and held-out test sets. This ensures that both partitions include samples from each dataset. The validation sets are used for iterative regression testing and accession-specific correction, whereas the held-out sets are reserved for final testing after the database has passed the regression test and has been locked. Neither partition is used to develop the general curation filters or select their thresholds.

#### 4.6.1 Regression validation

Regression testing in software engineering determines whether a modification has harmed existing functionality. We apply the same principle to database expansion. The regression-validation partitions of the eight evaluation datasets described in Methods 4.2.3 are classified against the candidate expanded database using Kraken2 and the results are evaluated against the same target panel using the evaluation framework described in Methods 4.5. The in silico inclusivity and contrived LoD samples are two types of controlled positive datasets that provide a known ground truth for evaluating true and false positive assignments. Contrived LoD samples are dilution series of known respiratory pathogens, testing whether the expected pathogen signals remain detectable even at low input concentrations. Clinical samples complement these controlled datasets by providing real metagenomic background sequences. Positive clinical samples additionally contain circulating strains that may diverge from their corresponding RefSeq sequences, whereas negative clinical samples provide backgrounds in which no target pathogen is expected. For both positive and negative clinical samples, labels are assigned using the assembly-based evaluation framework described in Methods 4.5. The in silico exclusivity dataset tests whether reads from non-target neighbors within the same genus, family, or order as a target pathogen are incorrectly assigned to the target panel.

True-positive and false-positive reads are assigned as described in Methods 4.5, and the sample-level thresholds depend on the dataset type. In silico datasets have a fixed number of simulated read pairs, so their thresholds are expressed as fractions of the sample’s read pairs. An inclusivity sample passes when at least 95% of its read pairs are true positives and every other target pathogen is assigned fewer than 1% of its read pairs. Here, unlike in Methods 4.5, true positives also include reads assigned to ancestors of the target. An exclusivity sample passes when every target pathogen is assigned fewer than 1% of its read pairs. Contrived LoD and clinical samples vary in sequencing depth, and viral reads make up only part of each sample alongside host and other background reads, so their thresholds are absolute read counts. A sample passes when every expected target pathogen is supported by more than ten true-positive reads and every unexpected target pathogen is assigned fewer than ten false-positive reads. A contrived LoD sample whose ground truth contains ten or fewer reads of the spiked virus cannot meet the detection threshold regardless of the database. Such samples are reported as not evaluable and excluded from the pass rates.

A dataset passes when at least 95% of its samples meet these criteria, and the candidate database passes regression validation when every dataset passes.

When a candidate database fails regression testing, the reads responsible for the failure are traced to their source accessions, and these sequences are excluded. The database is then rebuilt from the same repository snapshots using the updated exclusion list, without changing the curation filters or their thresholds, and the validation sets are evaluated again. This provides a targeted correction for unknown database contamination rather than treating validation as an additional filter. Failures that are not due to a defective accession remain findings against the candidate database and are not resolved by sequence exclusion, such as hash collisions [8]. No accession-specific exclusions from regression-validation test were applied to Kascade database of July 2026 snapshot.

#### 4.6.2 Held-out release testing

After the database passes regression testing, the database is locked and the held-out test sets are evaluated once using the same acceptance criteria applied during regression validation. The held-out test samples are not used to identify any additional accessions to exclude. A database is approved for release only if every held-out dataset meets its acceptance criteria. If any held-out test set fails, the failure is recorded against the locked database, and that version is not released.

### 4.7 Automated workflow implementation

The complete workflow was implemented as an automated and reproducible Nextflow [57] pipeline, which includes sequence library retrieval, preprocessing, filtering, database construction, regression validation, and release testing. For sequence library retrieval, the pipeline uses the download script distributed with TDKC[28]. The pipeline is designed to be executed periodically to capture newly submitted circulating strains from NCBI Viral NT and continuously improve diagnostic sensitivity. A full rebuild from a new snapshot, from download through validation, takes about 39 hours of wall time (Table S5).

Each run is intended to publish a versioned public release containing the final Kascade database (hash.k2d, taxo.k2d, opts.k2d), the accession-to-taxID map of every included sequence, the curated Viral NT sequence library, a log of every removed accession with the filter responsible, per-target clade sequence and minimizer counts, and the validation report. The baseline Kraken2 Standard database, RefSeq libraries, and the raw Viral NT download and metadata used for the run are archived internally, so any release can be rebuilt.

### 4.8 Benchmarking details

To evaluate our database expansion against existing metagenomic classification tools, all comparator workflows were run on their provided standard reference configurations and default parameters to ensure strict experimental reproducibility. Except for CZID, which was processed through its dedicated cloud infrastructure, all tools were executed locally on a 2.50 GHz Intel Xeon Platinum 8259CL CPU (16 cores, 32 vCPUs) and 128 GB of RAM.

#### Kraken2 (v2.17.1)

Our construction of the “standard” database is built on RefSeq data, including RefSeq (2026-07-20, release 235) [51] virus, *Homo sapiens*, bacteria, archaea, plasmid, protozoa, fungi, and adapter vector (UniVec Core) libraries (Table S3), using default k-mer length 35 with 31-length minimizers. Any reference to a RefSeq standard dataset refers to these listed libraries. The expanded database uses the same data and parameters, with the exception of the viral curation from our method pipeline.

#### CLARK-l (v1.4.5.0-a)

Full-mode CLARK indexes every overlapping k-mer in the reference set, and the resulting memory requirement for database construction exceeded the resources available to us. Therefore, we used CLARK-l, which uses a sparser database. CLARK-l database was built on RefSeq data (2026-09-24), including *Homo sapiens*, bacteria, viruses, plasmid, plastid, fungi, and protozoa libraries. The database was assigned at species rank.

#### Centrifuger (v1.1.3)

We used the cfr_hpv+gbsarscov2 Centrifuger index (built 2023/10/01), which combines RefSeq human, bacterial, archaeal, and viral sequences with SARS-CoV-2 variant genomes from GenBank [15]. The summary read counts are produced using Centrifuger’s provided Kraken2 report generator.

#### Sylph (v0.9.0)

Sylph sketching was performed on the same library used to construct the Kraken2 databases, including RefSeq (download 2026-07-20) archaea, protozoa, plasmid, viral, *Homo sapiens*, and bacteria libraries, and the NCBI Viral NT genomes used for the expanded index. We use a sampling rate of one in 100 k-mers for plasmids and viruses and one in 200 for archaea, bacteria, and *Homo sapiens* libraries, with *k* = 31 [29]. Because we are interested in capturing viruses, we use a minimum k-mer count of 10 per Sylph’s recommendation for viral reads and reference genomes of shorter length. We use Sylph’s --estimate-read-counts option to approximate the read counts, which multiplies abundance fractions by total read count. We use https://ftp.ncbi.nih.gov/pub/taxonomy/accession2taxid/nucl_gb.accession2taxid.gz to group accessions by taxIDs and sum totals for the per-taxon totals, propagating counts up the tree to form clade-level read counts.

#### Kaiju (v1.10.1)

We used Kaiju’s prebuilt RefSeq database (2024-08-14), which indexes protein sequences translated from genome assemblies of archaea and bacteria together with viral protein sequences from NCBI RefSeq [16]. Kaiju classifies reads by finding maximum exact matches against this protein-level index (greedy mode, default parameters). We map each assigned sequence to its taxID in the same manner as with Sylph, and report read counts aggregated across each taxon.

#### Zephyr (v3.2.2.0)

All samples were run using the SecureBio Zephyr nao-mgs-workflow pipeline (https://github.com/securebio/nao-mgs-workflow), with an index built August 4, 2026 from the Kraken2 k2_standard_20260226 database, NCBI new_taxdump, all GenBank and RefSeq viral genome assemblies under Viruses (10239), the CHM13 v2.0 human reference, and SILVA 138.2 (SSU/LSU). The index build also downloads the NCBI core_nt BLAST database, which the workflow uses only for optional validation and which was not used in our runs. All run parameters were left at the shipped default configuration values (Bowtie2 normalized score threshold of 20 for calling human-infecting-virus reads, with multi-mapping reads resolved by LCA).

#### RVDB

We use the RVDB clustered curation from May 5, 2026, downloaded from https://rvdb.dbi.udel.edu/, and create a Kraken2 index using this library of viruses and the earlier-mentioned RefSeq standard dataset (Table S3). Results are reported in the same manner as Kraken2 with reads aggregated across each taxon.

#### CZID (v8.3)

All samples were run using the CZID mNGS Illumina Pipeline[38]. CZID counts each paired-end read as its own mapped read and randomly subsamples down to 2 million reads so we recounted from the raw read mappings to make it a fair comparison with the other methods. If both paired ends mapped to the same taxID, we assigned the read to that taxID; if both ends mapped to different taxIDs, we assigned the read to their LCA; if only one end mapped, we assigned the mapped taxID to the read. After this we assigned reads removed in the deduplication step to the read they were duplicates of. We then count the assignments to each taxon and divide by the subsampling ratio to get an estimated number of reads assigned to each taxon for each sample.

## 5 Data availability

All data used in this study are publicly available.

### Reference sequences

Viral nucleotide sequences were retrieved from NCBI Virus (https://www.ncbi.nlm.nih.gov/labs/virus/vssi/), which draws from NCBI GenBank[17], on July 20, 2026. The full accession list for the snapshot, and the accession list for the resulting expanded databases are provided in the GitHub repository (https://github.com/SwabSeq/Kascade).

### Contaminant reference data

UniVec (build July 20, 2026) was retrieved from https://ftp.ncbi.nlm.nih.gov/pub/UniVec/[33]. Prebuilt Kraken2 indices for SILVA 138 SSU, Greengenes, and RDP 11.5 are distributed at https://benlangmead.github.io/aws-indexes/k2, and the SILVA 138.2 LSU index was retrieved from https://www.arb-silva.de/archive/release_138_2/Kraken2/2.1.6/LSU.

### Target taxa list

The target pathogens are listed in Table S2 and provided in the GitHub repository (https://github.com/SwabSeq/Kascade).

### Kascade database

The Kascade database is available in Zenodo (https://doi.org/10.5281/zenodo.23843250) under the Creative Commons Attribution-NonCommercial 4.0 International (CC BY-NC 4.0) license.

### Sequencing data

Reads from the contrived LoD samples are deposited in the NCBI Sequence Read Archive.

## 6 Code availability

The curation pipeline is not publicly released. The resulting Kascade database is available in Zenodo, and the accession lists and target list are available in the GitHub repository (Section 5).

## 7 Acknowledgements

The work described in this manuscript was funded in part with federal funds from the U.S. Department of Health and Human Services (HHS); Administration for Strategic Preparedness and Response (ASPR); Biomedical Advanced Research and Development Authority (BARDA), under contract number 75A50124C00051. The contract and federal funding are not an endorsement of the study results, product or organization. Additional support was provided by the National Institutes of Health under grant AI177859.

## 8 Author contributions

S.L. contributed Conceptualization, Methodology, Software, Validation, Formal analysis, Investigation, Data curation, Visualization, Project administration, Writing –original draft, and Writing – review & editing. W.O. contributed Methodology, Software, Formal analysis, Investigation, Visualization, Writing – original draft, and Writing – review & editing. V.Ag. contributed Validation, Investigation, Visualization, Writing – original draft, and Writing – review & editing. J.Q. and T.T. contributed Investigation. T.J. and V.Ab. contributed Investigation and Writing – review & editing. C.L. and V.Ar. contributed Methodology. E.E. contributed Conceptualization, Methodology, Validation, Investigation, Formal Analysis, Data curation, Supervision, Funding acquisition, Writing – original draft, and Writing – review & editing.

## 10 Abbreviations

CI/CD: continuous integration and continuous delivery
H/B: human and bacterial contamination filter
LCA: lowest common ancestor
LLM: large language model
LoD: limipt of detection
LSU: large subunit
NCBI: National Center for Biotechnology Information
nr: NCBI non-redundant protein database
nt: NCBI nucleotide database
PCR: polymerase chain reaction
rRNA: ribosomal RNA
SSU: small subunit
TPCF: target pathogen compatibility filter

## Supplementary S1: Target pathogens in RefSeq

**Table S1:** Top-level target pathogen groups, representative taxonomic-ID(s), and the number of associated RefSeq sequences included in the baseline reference database. Subtypes are aggregated under the parent taxon: Influenza A H1N1/H3N2/H5N1 under Influenza A (11320); Rhinovirus A/B/C and Enterovirus D68 under *Enterovirus*, to which the rhinoviruses belong taxonomically; individual Parainfluenza serotypes (HPIV-1–4) under Parainfluenza viruses; and Rotavirus A–C and Human mastadenovirus B–D under *Rotavirus* and *Mastadenovirus*, respectively. Counts refer to the number of RefSeq sequence records per taxon or aggregated across taxa. “Other targets” aggregates the remaining 209 taxa from the target list that fall outside the top-level groups above. Our target list includes 26 taxa which have no sequences in RefSeq, and therefore become relevant in our sequence additions from GenBank.

| **Target Pathogen Group** | **taxonomic-ID (representative)** | **# RefSeq Sequences** |
|---|---|---|
| Human coronavirus HKU1 | 290028 | 1 |
| Human coronavirus OC43 | 31631 | 1 |
| Human coronavirus NL63 | 277944 | 1 |
| Human coronavirus 229E | 11137 | 2 |
| Human metapneumovirus | 162145 | 1 |
| Enterovirus | 12059, 147711, 147712, 463676 | 30 |
| Human orthopneumovirus / RSV | 11250 | 3 |
| Influenza A | 11320, 114727, 119210 | 56 |
| Influenza B | 11520 | 8 |
| Influenza C | 11552 | 7 |
| SARS-CoV-2 | 2697049 | 1 |
| Parainfluenza viruses | 12730, 11216, 2560525, 11224, 11226 | 6 |
| Adenovirus | 10509 | 79 |
| Human betaherpesvirus 5 | 10359 | 1 |
| Human alphaherpesvirus 1 | 10298 | 1 |
| Measles morbillivirus | 11234 | 1 |
| Mumps orthorubulavirus | 2560602 | 1 |
| Rotavirus | 10912 | 132 |
| Monkeypox virus | 10244 | 2 |
| Other (209 taxa) | – | 432 |
|  |  | **766** |

**Table S2:**
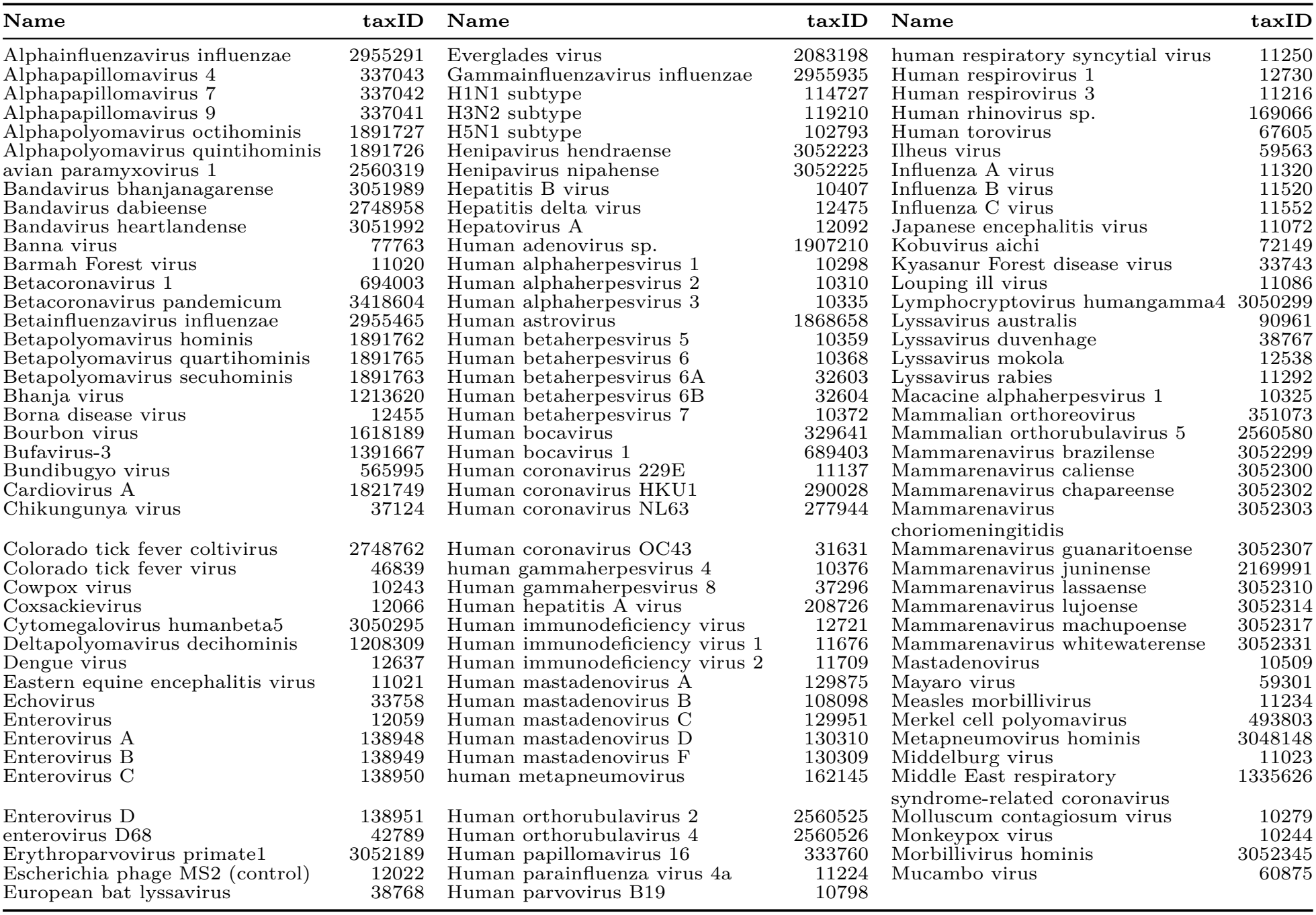
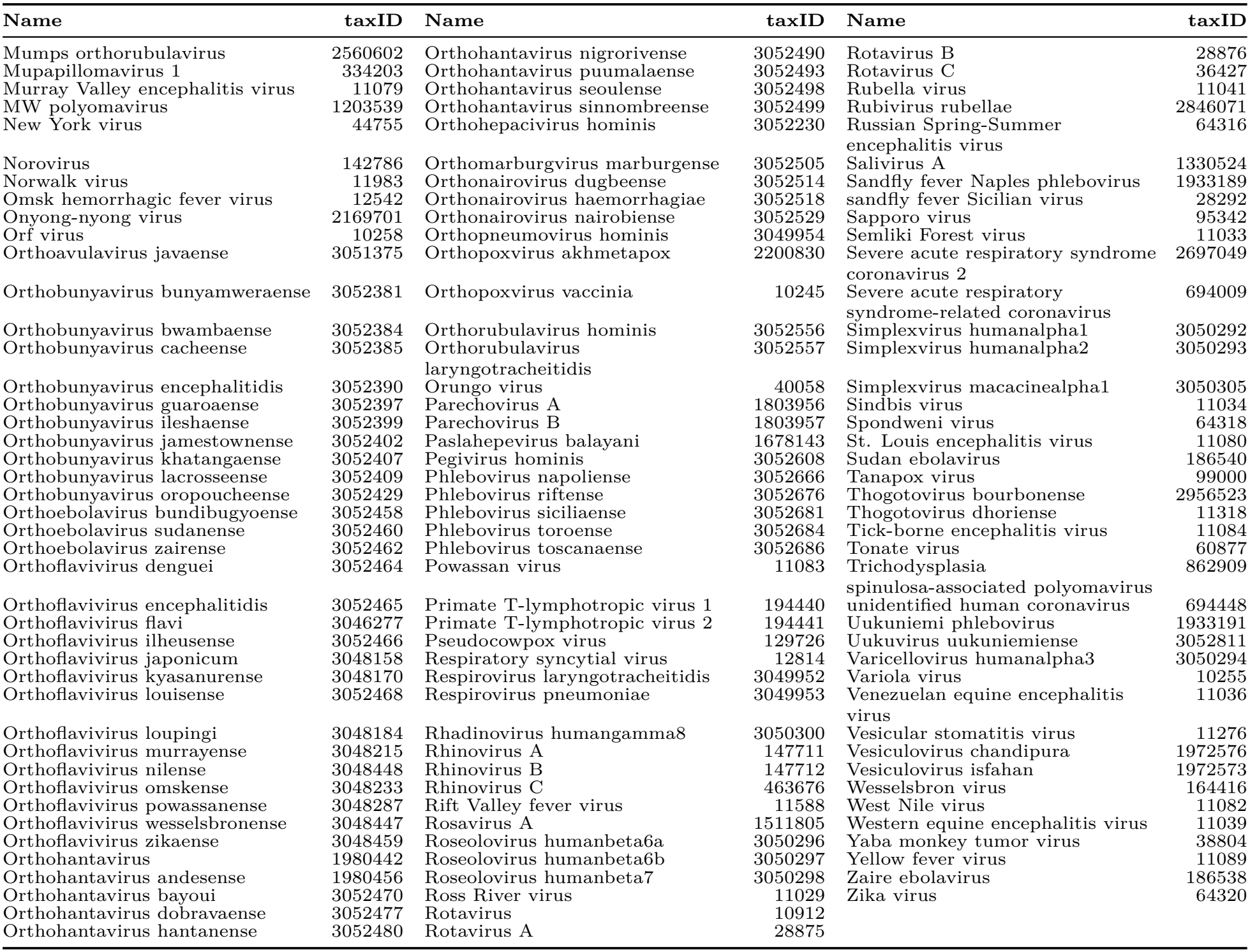
Complete list of the 255 target taxa. Names and taxonomic IDs (taxIDs) follow the current NCBI Taxonomy.

| **Name** | **taxID** | **Name** | **taxID** | **Name** | **taxID** |
|---|---|---|---|---|---|
| Alphainfluenzavirus influenzae | 2955291 | Everglades virus | 2083198 | human respiratory syncytial virus | 11250 |
| Alphapapillomavirus 4 | 337043 | Gammainfluenzavirus influenzae | 2955935 | Human respirovirus 1 | 12730 |
| Alphapapillomavirus 7 | 337042 | H1N1 subtype | 114727 | Human respirovirus 3 | 11216 |
| Alphapapillomavirus 9 | 337041 | H3N2 subtype | 119210 | Human rhinovirus sp. | 169066 |
| Alphapolyomavirus octihominis | 1891727 | H5N1 subtype | 102793 | Human torovirus | 67605 |
| Alphapolyomavirus quintihominis | 1891726 | Henipavirus hendraense | 3052223 | Ilheus virus | 59563 |
| avian paramyxovirus 1 | 2560319 | Henipavirus nipahense | 3052225 | Influenza A virus | 11320 |
| Bandavirus bhanjanagarense | 3051989 | Hepatitis B virus | 10407 | Influenza B virus | 11520 |
| Bandavirus dabieense | 2748958 | Hepatitis delta virus | 12475 | Influenza C virus | 11552 |
| Bandavirus heartlandense | 3051992 | Hepatovirus A | 12092 | Japanese encephalitis virus | 11072 |
| Banna virus | 77763 | Human adenovirus sp. | 1907210 | Kobuvirus aichi | 72149 |
| Barmah Forest virus | 11020 | Human alphaherpesvirus 1 | 10298 | Kyasanur Forest disease virus | 33743 |
| Betacoronavirus 1 | 694003 | Human alphaherpesvirus 2 | 10310 | Louping ill virus | 11086 |
| Betacoronavirus pandemicum | 3418604 | Human alphaherpesvirus 3 | 10335 | Lymphocryptovirus humangamma4 | 3050299 |
| Betainfluenzavirus influenzae | 2955465 | Human astrovirus | 1868658 | Lyssavirus australis | 90961 |
| Betapolyomavirus hominis | 1891762 | Human betaherpesvirus 5 | 10359 | Lyssavirus duvenhage | 38767 |
| Betapolyomavirus quartihominis | 1891765 | Human betaherpesvirus 6 | 10368 | Lyssavirus mokola | 12538 |
| Betapolyomavirus secuhominis | 1891763 | Human betaherpesvirus 6A | 32603 | Lyssavirus rabies | 11292 |
| Bhanja virus | 1213620 | Human betaherpesvirus 6B | 32604 | Macacine alphaherpesvirus 1 | 10325 |
| Borna disease virus | 12455 | Human betaherpesvirus 7 | 10372 | Mammalian orthoreovirus | 351073 |
| Bourbon virus | 1618189 | Human bocavirus | 329641 | Mammalian orthorubulavirus 5 | 2560580 |
| Bufavirus-3 | 1391667 | Human bocavirus 1 | 689403 | Mammarenavirus brazilense | 3052299 |
| Bundibugyo virus | 565995 | Human coronavirus 229E | 11137 | Mammarenavirus caliense | 3052300 |
| Cardiovirus A | 1821749 | Human coronavirus HKU1 | 290028 | Mammarenavirus chapareense | 3052302 |
| Chikungunya virus | 37124 | Human coronavirus NL63 | 277944 | Mammarenavirus choriomeningitidis | 3052303 |
| Colorado tick fever coltivirus | 2748762 | Human coronavirus OC43 | 31631 | Mammarenavirus guanaritoense | 3052307 |
| Colorado tick fever virus | 46839 | human gammaherpesvirus 4 | 10376 | Mammarenavirus juninense | 2169991 |
| Cowpox virus | 10243 | Human gammaherpesvirus 8 | 37296 | Mammarenavirus lassaense | 3052310 |
| Coxsackievirus | 12066 | Human hepatitis A virus | 208726 | Mammarenavirus lujoense | 3052314 |
| Cytomegalovirus humanbeta5 | 3050295 | Human immunodeficiency virus | 12721 | Mammarenavirus machupoense | 3052317 |
| Deltapolyomavirus decihominis | 1208309 | Human immunodeficiency virus 1 | 11676 | Mammarenavirus whitewaterense | 3052331 |
| Dengue virus | 12637 | Human immunodeficiency virus 2 | 11709 | Mastadenovirus | 10509 |
| Eastern equine encephalitis virus | 11021 | Human mastadenovirus A | 129875 | Mayaro virus | 59301 |
| Echovirus | 33758 | Human mastadenovirus B | 108098 | Measles morbillivirus | 11234 |
| Enterovirus | 12059 | Human mastadenovirus C | 129951 | Merkel cell polyomavirus | 493803 |
| Enterovirus A | 138948 | Human mastadenovirus D | 130310 | Metapneumovirus hominis | 3048148 |
| Enterovirus B | 138949 | Human mastadenovirus F | 130309 | Middelburg virus | 11023 |
| Enterovirus C | 138950 | human metapneumovirus | 162145 | Middle East respiratory syndrome-related coronavirus | 1335626 |
| Enterovirus D | 138951 | Human orthorubulavirus 2 | 2560525 | Molluscum contagiosum virus | 10279 |
| enterovirus D68 | 42789 | Human orthorubulavirus 4 | 2560526 | Monkeypox virus | 10244 |
| Erythroparvovirus primate1 | 3052189 | Human papillomavirus 16 | 333760 | Morbillivirus hominis | 3052345 |
| Escherichia phage MS2 (control) | 12022 | Human parainfluenza virus 4a | 11224 | Mucambo virus | 60875 |
| European bat lyssavirus | 38768 | Human parvovirus B19 | 10798 |  |  |
| **Name** | **taxID** | **Name** | **taxID** | **Name** | **taxID** |
| Mumps orthorubulavirus | 2560602 | Orthohantavirus nigrorivense | 3052490 | Rotavirus B | 28876 |
| Mupapillomavirus 1 | 334203 | Orthohantavirus puumalaense | 3052493 | Rotavirus C | 36427 |
| Murray Valley encephalitis virus | 11079 | Orthohantavirus seoulense | 3052498 | Rubella virus | 11041 |
| MW polyomavirus | 1203539 | Orthohantavirus sinnombreense | 3052499 | Rubivirus rubellae | 2846071 |
| New York virus | 44755 | Orthohepacivirus hominis | 3052230 | Russian Spring-Summer encephalitis virus | 64316 |
| Norovirus | 142786 | Orthomarburgvirus marburgense | 3052505 | Salivirus A | 1330524 |
| Norwalk virus | 11983 | Orthonairovirus dugbeense | 3052514 | Sandfly fever Naples phlebovirus | 1933189 |
| Omsk hemorrhagic fever virus | 12542 | Orthonairovirus haemorrhagiae | 3052518 | sandfly fever Sicilian virus | 28292 |
| Onyong-nyong virus | 2169701 | Orthonairovirus nairobiense | 3052529 | Sapporo virus | 95342 |
| Orf virus | 10258 | Orthopneumovirus hominis | 3049954 | Semliki Forest virus | 11033 |
| Orthoavulavirus javaense | 3051375 | Orthopoxvirus akhmetapox | 2200830 | Severe acute respiratory syndrome coronavirus 2 | 2697049 |
| Orthobunyavirus bunyamweraense | 3052381 | Orthopoxvirus vaccinia | 10245 | Severe acute respiratory syndrome-related coronavirus | 694009 |
| Orthobunyavirus bwambaense | 3052384 | Orthorubulavirus hominis | 3052556 | Simplexvirus humanalpha1 | 3050292 |
| Orthobunyavirus cacheense | 3052385 | Orthorubulavirus laryngotracheitidis | 3052557 | Simplexvirus humanalpha2 | 3050293 |
| Orthobunyavirus encephalitidis | 3052390 | Orungo virus | 40058 | Simplexvirus macacinealpha1 | 3050305 |
| Orthobunyavirus guaroaense | 3052397 | Parechovirus A | 1803956 | Sindbis virus | 11034 |
| Orthobunyavirus ileshaense | 3052399 | Parechovirus B | 1803957 | Spondweni virus | 64318 |
| Orthobunyavirus jamestownense | 3052402 | Paslahepevirus balayani | 1678143 | St. Louis encephalitis virus | 11080 |
| Orthobunyavirus khatangaense | 3052407 | Pegivirus hominis | 3052608 | Sudan ebolavirus | 186540 |
| Orthobunyavirus lacrosseense | 3052409 | Phlebovirus napoliense | 3052666 | Tanapox virus | 99000 |
| Orthobunyavirus oropoucheense | 3052429 | Phlebovirus riftense | 3052676 | Thogotovirus bourbonense | 2956523 |
| Orthoebolavirus bundibugyoense | 3052458 | Phlebovirus siciliaense | 3052681 | Thogotovirus dhoriense | 11318 |
| Orthoebolavirus sudanense | 3052460 | Phlebovirus toroense | 3052684 | Tick-borne encephalitis virus | 11084 |
| Orthoebolavirus zairense | 3052462 | Phlebovirus toscanaense | 3052686 | Tonate virus | 60877 |
| Orthoflavivirus denguei | 3052464 | Powassan virus | 11083 | Trichodysplasia spinulosa-associated polyomavirus | 862909 |
| Orthoflavivirus encephalitidis | 3052465 | Primate T-lymphotropic virus 1 | 194440 | unidentified human coronavirus | 694448 |
| Orthoflavivirus flavi | 3046277 | Primate T-lymphotropic virus 2 | 194441 | Uukuniemi phlebovirus | 1933191 |
| Orthoflavivirus ilheusense | 3052466 | Pseudocowpox virus | 129726 | Uukuvirus uukuniemiense | 3052811 |
| Orthoflavivirus japonicum | 3048158 | Respiratory syncytial virus | 12814 | Varicellovirus humanalpha3 | 3050294 |
| Orthoflavivirus kyasanurense | 3048170 | Respirovirus laryngotracheitidis | 3049952 | Variola virus | 10255 |
| Orthoflavivirus louisense | 3052468 | Respirovirus pneumoniae | 3049953 | Venezuelan equine encephalitis virus | 11036 |
| Orthoflavivirus loupingi | 3048184 | Rhadinovirus humangamma8 | 3050300 | Vesicular stomatitis virus | 11276 |
| Orthoflavivirus murrayense | 3048215 | Rhinovirus A | 147711 | Vesiculovirus chandipura | 1972576 |
| Orthoflavivirus nilense | 3048448 | Rhinovirus B | 147712 | Vesiculovirus isfahan | 1972573 |
| Orthoflavivirus omskense | 3048233 | Rhinovirus C | 463676 | Wesselsbron virus | 164416 |
| Orthoflavivirus powassanense | 3048287 | Rift Valley fever virus | 11588 | West Nile virus | 11082 |
| Orthoflavivirus wesselsbronense | 3048447 | Rosavirus A | 1511805 | Western equine encephalitis virus | 11039 |
| Orthoflavivirus zikaense | 3048459 | Roseolovirus humanbeta6a | 3050296 | Yaba monkey tumor virus | 38804 |
| Orthohantavirus | 1980442 | Roseolovirus humanbeta6b | 3050297 | Yellow fever virus | 11089 |
| Orthohantavirus andesense | 1980456 | Roseolovirus humanbeta7 | 3050298 | Zaire ebolavirus | 186538 |
| Orthohantavirus bayoui | 3052470 | Ross River virus | 11029 | Zika virus | 64320 |
| Orthohantavirus dobravaense | 3052477 | Rotavirus | 10912 |  |  |
| Orthohantavirus hantanense | 3052480 | Rotavirus A | 28875 |  |  |

## Supplementary S2: Composition of the curated expansion and Kascade database

**Table S3:** Composition of the Kascade database. Kascade database combines RefSeq libraries with the curated Viral NT sequences. Number of sequences and the size of each library, minimizer counts, hash table sizes are reported for the standard Kraken2 and Kascade database.

| Database | Library | # Sequences | Size (GB) | # Minimizers | Hash Table (GB) |
|---|---|---|---|---|---|
| Standard Kraken2 (RefSeq) | Bacteria | 169,072 | 308.24 |  |  |
|  | Plasmid | 135,937 | 11.25 |  |  |
|  | Fungi | 2,330 | 3.84 |  |  |
|  | Human (GRCh38) | 705 | 3.34 |  |  |
|  | Archaea | 1,421 | 2.17 |  |  |
|  | Protozoa | 12,280 | 1.53 |  |  |
|  | Viral | 18,569 | 0.56 |  |  |
|  | UniVec Core | 3,155 | <0.01 |  |  |
|  | Subtotal (Standard) | 343,469 | 330.94 | 20,193,797,888 | 115.55 |
| Expansion | Curated Viral NT | 4,840,407 | 15.51 | 102,624,987 |  |
|  | Subtotal (added) | 4,840,407 | 15.51 | 102,624,987 |  |
| **Kascade (total)** |  | **5,183,876** | **346.45** | **20,296,422,875** | **116.14** |

**Figure S1:**
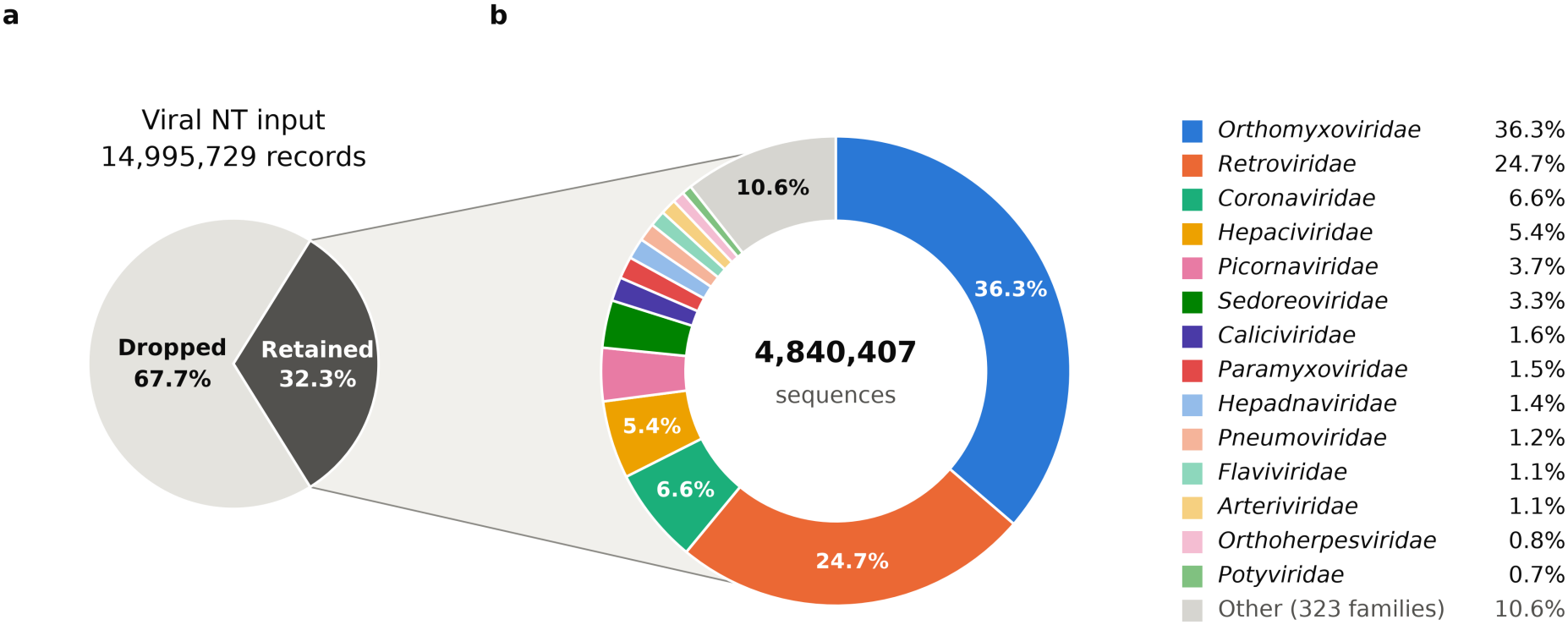
Composition of the Viral NT database before and after filtering. (a) Of the 14,995,729 Viral NT records from the July 2026 snapshot, 10,155,322 (67.7%) were removed by the filters and 4,840,407 (32.3%) were kept in the final database. (b) retained sequences by viral family. The 14 largest families are shown and the other 323 families are grouped as “Other”. Percentages are of all retained sequences

## Supplementary S3: Clinical sample contig alignments

**Table S4:** Contig alignment results for clinical swab samples, showing the detected pathogen group, aligned reference taxIDs, number of contigs, and best alignment statistics per well. After assembling each sample, the contigs are aligned to a library of viruses. Contigs at least 200 bp long with at least 80% identity to a reference in the library are considered true positive matches. The wells are labeled A01–H12. Any well absent from the table did not have a qualifying viral contig, and is considered negative for the target infections.

| **Well ID** | **Taxon** | **Name** | **Alignment Taxa** | **# Contigs** | **Max Matching Bases** | **Max Identity (%)** | **Max Coverage** |
|---|---|---|---|---|---|---|---|
| A05 | 3418604 | *Betacoronavirus pandemicum* | 2697049 | 8 | 11853 | 100.000000 | 1.000000 |
| A07 | 3418604 | *Betacoronavirus pandemicum* | 2697049 | 1 | 401 | 99.751000 | 0.997512 |
| A09 | 3418604 | *Betacoronavirus pandemicum* | 2697049 | 2 | 920 | 100.000000 | 1.000000 |
| A11 | 3418604 | *Betacoronavirus pandemicum* | 2697049 | 1 | 29669 | 99.919000 | 0.992706 |
| B02 | 3418604 | *Betacoronavirus pandemicum* | 2697049 | 2 | 5422 | 100.000000 | 1.000000 |
| C02 | 3418604 | *Betacoronavirus pandemicum* | 2697049 | 1 | 313 | 100.000000 | 1.000000 |
| C11 | 3418604 | *Betacoronavirus pandemicum* | 2697049 | 4 | 3137 | 100.000000 | 1.000000 |
| C12 | 3418604 | *Betacoronavirus pandemicum* | 2697049 | 2 | 3669 | 100.000000 | 0.997175 |
| D03 | 3418604 | *Betacoronavirus pandemicum* | 2697049 | 6 | 8265 | 100.000000 | 1.000000 |
| D05 | 3418604 | *Betacoronavirus pandemicum* | 2697049 | 8 | 13607 | 100.000000 | 1.000000 |
| D07 | 3418604 | *Betacoronavirus pandemicum* | 2697049 | 2 | 7014 | 99.858000 | 0.997361 |
| D10 | 3418604 | *Betacoronavirus pandemicum* | 2697049 | 2 | 2190 | 100.000000 | 1.000000 |
| D11 | 12059 | *Enterovirus* | 1418033 | 1 | 6913 | 99.353000 | 0.980150 |
| D12 | 3418604 | *Betacoronavirus pandemicum* | 2697049 | 1 | 320 | 100.000000 | 1.000000 |
| E01 | 2955291 | *Alphainfluenzavirus influenzae* | 11320 | 1 | 1251 | 99.920000 | 0.944864 |
| E03 | 3418604 | *Betacoronavirus pandemicum* | 2697049 | 2 | 18594 | 99.930000 | 0.993745 |
| E04 | 3418604 | *Betacoronavirus pandemicum* | 2697049 | 1 | 2478 | 100.000000 | 0.978673 |
| E07 | 3418604 | *Betacoronavirus pandemicum* | 2697049 | 4 | 12339 | 100.000000 | 0.993958 |
| E09 | 3418604 | *Betacoronavirus pandemicum* | 2697049 | 6 | 7896 | 100.000000 | 1.000000 |
| E10 | 3418604 | *Betacoronavirus pandemicum* | 2697049 | 1 | 2751 | 100.000000 | 0.988502 |
| F01 | 12059 | *Enterovirus* | 147679 | 2 | 3095 | 99.446000 | 0.994460 |
| F02 | 3418604 | *Betacoronavirus pandemicum* | 2697049 | 1 | 2239 | 99.955000 | 0.992465 |
| F03 | 12059 | *Enterovirus* | 2045069 | 1 | 6707 | 96.866000 | 0.955685 |
| F03 | 3418604 | *Betacoronavirus pandemicum* | 2697049 | 1 | 4109 | 100.000000 | 0.986318 |
| F07 | 12059 | *Enterovirus* | 147711 | 2 | 1862 | 100.000000 | 1.000000 |
| F10 | 12059 | *Enterovirus* | 167326 | 2 | 1384 | 99.069000 | 0.990694 |
| F11 | 3418604 | *Betacoronavirus pandemicum* | 2697049 | 4 | 18734 | 100.000000 | 1.000000 |
| G04 | 3418604 | *Betacoronavirus pandemicum* | 2697049 | 10 | 14871 | 100.000000 | 1.000000 |
| G09 | 12059 | *Enterovirus* | 1418033 | 2 | 4968 | 99.779000 | 0.992407 |
| G11 | 3418604 | *Betacoronavirus pandemicum* | 2697049 | 5 | 9012 | 100.000000 | 1.000000 |
| H02 | 12059 | *Enterovirus* | 463676 | 2 | 4884 | 99.026000 | 0.990260 |
| H04 | 3418604 | *Betacoronavirus pandemicum* | 2697049 | 1 | 1435 | 100.000000 | 0.980861 |
| H12 | 12059 | *Enterovirus* | 1219416 | 2 | 2115 | 99.342000 | 0.992743 |

## Supplementary S4: Pipeline build time

**Table S5:** Wall time of each step in building and releasing the Kascade database from the July 2026 NCBI snapshot. Each time comes from a single run with 32 threads on a 32-vCPU machine, except the annotation filter, which ran on a single NVIDIA H100 GPU. Download times depend on network conditions.

| **Step** | **Wall time** |
|---|---|
| Snapshot download and preparation | 1 h 49 min |
| Standard RefSeq download and index build | 18 h 14 min |
| Curation | 6 h 2 min |
| SARS-CoV-2 lineage representatives | 56 min |
| Low-complexity masking | 6 min |
| Placeholder, TPCF, H/B, and adapter masking | 1 h 52 min |
| Annotation filter (LLM) | 3 h 8 min |
| Kascade index build | 11 h 27 min |
| Regression validation and release testing | 1 h 30 min |
| **Total** | **39 h 2 min** |

## Footnotes

1 We will often colloquially refer to minimizers[5] as k-mers.

